# CREB induces a transforming-neuroendocrine molecular landscape to promote merkel cell carcinoma development

**DOI:** 10.64898/2026.12.14.773839

**Authors:** Fulgencio Ruso-Julve, Virginia Álvarez, Maria Merino-San Marcos, Leandra Reguero del Cura, Marisa Junco-Martín, Rumeysa Basdas, Ruth Alonso-Alonso, Anna Esteve-Codina, Marta Gut, Marta Rodriguez, Juan Torre-Castro, Laura Quevedo, Nuria Garcia-Diaz, Juan Irure, Miguel Ángel Piris, Marcos Antonio González-López, Nerea Martínez-Magunacelaya, José Antonio López-Guerrero, Ignacio Varela, Beatriz Llombart, Carmen González-Vela, José Pedro Vaqué

**Affiliations:** Dpto. Biología Molecular, Universidad de Cantabria_GRITHE-IDIVAL. Avda. Cardenal Herrera-Oria sn. 39011, Santander Spain; Dpto. Farmacología, Universidad de Cantabria-IDIVAL. Avda. Cardenal Herrera-Oria sn. 39011, Santander Spain; Dermatología-Hospital Universitario Marqués de Valdecilla-IDIVAL. Avda. Cardenal Herrera-Oria sn. 39011, Santander Spain; Fundación Jiménez Díaz, Madrid, CIBERONC; Centro Nacional de Análisis Genómico (CNAG), Baldiri Reixac 4, 08028 Barcelona, Spain. Universitat de Barcelona (UB), Barcelona, Spain; Instituto de Biomedicina y Biotecnología de Cantabria, Universidad de Cantabria-CSIC, Santander, Spain; Servicio de inmunología (HUMV)-Grupo de inmunopatología-IDIVAL; Biobanco IDIVAL Avda. Cardenal Herrera-Oria sn. 39011 Santander Spain; Instituto Valenciano de Oncología.; Department of Dermatology, Instituto Valenciano de Oncología. Prof. Beltran Baguera 8. 46009 Valencia, Spain; Servicio de Patología, Hospital Universitario Marqués de Valdecilla-IDIVAL. Av. de Valdecilla, 25, 39008 Santander, Spain

**Keywords:** Merkel Cell Carcinoma, transcriptomics, CREB, neuroendocrine, EGFR, FGFR, AURKB, RUNX1T1

## Abstract

**Background and aims:** Merkel Cell Carcinomas (MCCs) are malignant skin tumors with an increasing incidence and the highest mortality rate amongst skin cancers. The molecular pathogenesis of MCCs remains poorly understood as reflected by the current lack of effective targeted therapies for advanced cases. MCCs, display a neuroendocrine phenotype, from a yet unknown cellular/molecular origin and are divided in two types: Merkel cell polyomavirus (MCP+) cases (55-90% of the total) and a subset of non-viral cases with UV-derived mutational signatures, high mutational burdens and lower survival (UV+). Recently, activated CREB was associated with poorer MCC outcomes (HR=5.6) independently of multiple clinical variables and MCP status. Thus here, we aimed at studying the biology and the molecular mechanisms controlled by CREB in MCCs.

**Methods:** We studied CREB roles in the biology of MCCs using a combination of 2D cell cultures and, *in vivo,* using a chicken-derived CAM assay. In these settings, CREB was inhibited using conditional shRNA constructs or specific inhibitors. The activity of CREB and its effectors was characterized using comparative mRNA-seq and Nanostring-based transcriptomics in cells and in a cohort of 49 MCC cases.

**Results:** Activation of CREB in MCC cells was triggered by multiple mechanisms including the classical cAMP-PKA pathway and also by EGFR and FGFR. Inhibition of CREB impaired MCC cell proliferation and tumor growth in vivo. A comparative transcriptomic analysis in CREB-inactivated cells identified multiple genes and gene-sets commonly regulated by CREB regardless of MCC type or the activating stimuli. These hits are associated with known malignant activities like metastasis (e.g., *CXCR4*), proliferation (e.g., *AURKB*) or transcription (e.g., *RUNX1T1*). In addition, neuroendocrine markers like *CHGA, SSTR2* or *CHGB* were identified. In a cohort of MCC cases, CREB hits were differentially expressed when compared to epidermoid tumors. Moreover, *RUNX1T1* and *AURKB* were significantly deregulated in MCP+ and UV+ MCC cases respectively. Thus, we studied MCCs in the context of CREB and identified multiple molecular effectors, including specific candidate targets for therapy to explain important MCC malignant activities.

## BACKGROUND

Merkel Cell Carcinomas (MCCs hereon) are aggressive types of neuroendocrine (NE hereon) skin cancers with a rising incidence and a dismal prognosis (>40% mortality). MCCs are frequently detected in sun-exposed skin areas and lymph nodes. Soon after diagnosis they can disseminate to the liver, lungs, bones and less frequently to the brain (1–3). MCCs can arise through two different mechanisms of carcinogenesis. First, cases with clonal integration of the Merkel Cell Polyomavirus (MCPyV+; MCP+ hereon) and expression of a truncated large T antigen (LT) oncoprotein, as an early event frequently associated with immunosuppression. Second, MCPyV- tumors (UV+ hereon), with UV-mutational signatures with >60% of C>T and up to 5% of CC>TT transitions (of the total SNVs), high mutational loads comparable to cutaneous melanoma and a worsened prognosis when compared to MCP+ cases (4–6). MCC cells characteristically express multiple neuroendocrine markers (NE hereon) like normal Merkel cells do, but these are unlikely to be the cells from which MCCs arise. In this regard, whereas the cell of origin for UV+ cases can be a heavily mutated keratinocyte/epidermal precursor cell, that of MCP+ has not been established. Current candidates for this, include dermal fibroblasts, pro- or pre-B lymphocytes, or epidermal precursor (4,7). Advanced MCCs lack effective targeted therapies, they are sensitive to chemotherapy, but treatment soon becomes refractory (7). Regardless major genomic differences and PD-L1 expression levels, both types of MCCs respond similarly to immunotherapy using anti-PD1 or PDL1 checkpoint inhibitors (ICI hereafter)(8). In responders, there is a high risk of recurrence after discontinuing ICI, and this still constitutes and active field of clinical research and a solid foundation to develop more efficient therapeutic approaches (9).

The molecular pathogenesis of MCCs primarily consists on inactivating TP53 and RB by the action of viral proteins, like the LT-oncoprotein in MCP+ cases or by specific inactivating mutations in UV+ tumors. These alterations accelerate the proliferation rates of MCC cells which is common to other NE malignancies like small cell lung cancer(10). In addition, mutations in receptors tyrosine kinases (RTKs) like VEGFR or ERBB4(5) and deregulated NOTCH1/2, PI3K, MYCL and YAP/Hyppo signaling pathways are potential contributors to the biology of MCCs (11–14). CREB is an oncogenic transcription factor that can regulate approximately 4000 genes with CREB-binding sites in their promoters (15). It can actively deregulate cellular proliferation, metabolism and alter DNA repair, differentiation, inflammation, angiogenesis and survival (16). CREB is activated by phosphorylation, especially in Ser-133 in response to extracellular signals from the tumor microenvironment. Different kinases can phosphorylate CREB: 1) PKA, acting downstream hormone and G protein coupled receptors (GPCR) that can stimulate cAMP synthesis via adenylyl cyclase (AC); 2) ERK and AKT, acting downstream RTKs like IGFRs, FGFRs or EGFRs. 3) CAMKII and -IV in response to intracellular Ca^+2^ or 4) MSK1 acting downstream stress activated p38MAPK (16–19). Recently, activated CREB was identified as malignant determinant in MCP+ and UV+ MCCs, associated with poorer survival (HR=5.6) (5). In this work, we functionally studied the tumoral MCC activities carried out by CREB ex vivo and in vivo as well as characterized those genes and gene sets that are differentially expressed in a CREB context.

Overall, this work shows that CREB plays an important role in the biology of MCCs regardless of etiology. CREB transcriptionally controls the expression of NE markers and specifically regulates onco/anti oncogenic gene expression to explain its malignant roles. Human MCC specimens, display a robust CREB-dependent transforming-neuroendocrine phenotype with differential expression of RUNX1T1 (MCP+) and AURKB (UV+).

## MATERIALS AND METHODS

### Human cell lines and culture

Commercially available UV+ and MCP+ MCC cells were obtained form European Collection of Cell Cultures (ECACC, UK) vía Sigma, Aldrich (USA). All cells were specifically purchased for this project. MCC 13 (Ref: 10092302), MCC 14/2 (Ref: 10092303) and MCC 26 (Ref: 10092304), were cultured in Dulbecco’s Modified Eagle’s Medium (DMEM) (Corning, VA, USA) with 15% heat-inactivated fetal bovine serum (HI-FBS) (Gibco, Thermo Fisher Scientific, MA, USA). MKL-1 cells (Ref: 09111801) were cultured in RPMI-1640 (Lonza, Belgium) with 10% HI-FBS; and 293T (ATCC CRL-3216) cells were obtained from the American Type Cell Collection (ATCC, Rockville, MD) and cultured in DMEM with 10% HI-FBS. All culture medium were supplemented with glucose, L-glutamine, streptomycin sulphate and potassium penicillin (10000 U/L) (Lonza, Belgium). All cells were maintained in a humidified atmosphere at 37°C with 5% CO_2_. A detailed description of the MCC cell lines can be found in Supplementary Table S1.

### Generation of stable CREB knock down MCC cell lines

Doxyxycline inducible -shCREB1-1 and -2 (V3SH11252-226388421 and -7056328 respectively) and non targeting -shCTL control (VSC11653) MCC 13 and MCC 14/2 cells were generated by lentiviral infection with piSMART hEF1a/TurboGFP vectors (Dharmacon,, CO, USA) and were published elsewhere, (20). Briefly, lentiviral particles were produced by co-transfection of 293T cells using Trans-Lentiviral shRNA Packaging System (Dharmacon), according to the manufacture’s protocol. Transfected cells were selected with puromycin (1 μg/mL) for 7 days and maintained with 0.5 μg/mL. To induce shRNA expression, cells were incubated with doxycycline (1 μg/mL) (Sigma) for 72 h to effectively reduced CREB levels.

### Drugs

Infigratinib (BGJ 398; FGFRi), dacomitinib (PF299804; EGFRi), ponatinib (AP24534; PanRTKi) and selumetinib (AZD6244; MEKi) were purchased from Selleck Chemicals (Houston, TX). Forskolin (FSK), H89 dihydrochloride and compound i3 (666-15; CREBi) were purchased from Tocris Bioscience (UK). EGF and FGF2, were purchased from Sigma-Aldrich (MO, USA). All compounds were dissolved in the appropriate vehicle as indicated by the manufacturer.

### Chick embryo CAM model to study tumor development and tissue colonization

Tumor development and spontaneous tissue colonization in chick embryos were performed as described previously (21). Briefly, 5·10^5^ MCC cells were grafted onto the chorioallantoic membrane (CAM) of day 10 chick embryos (at that time embryos are naturally immunodeficient). Treatment was performed by adding 10 µL of the specific culture media without supplementation but with CREBi (666-15, 10 µM) or H89 (100 µM), on top of the graft every 2 days. Experiments were terminated on day 5 after grafting. Primary tumors were excised and weighed; and the distal CAM, livers, lungs and brains were harvested and analyzed for the number of human cells by quantitative *Alu* PCR (*Alu*-qPCR), as described elsewhere (21,22). For each primary graft, the number of human tumor cells was inferred from the Log(Alu/GAPDH) ratio (human Alu sequences relative to chicken GAPDH) by quantitative PCR, referred to a standard curve generated using known ratios of human/chicken cells, as described elsewhere (21).

The CAM model does not require obtaining ethics committee approval for animal experimentation. In many jurisdictions, chick embryos are not deemed sentient until day 17 of development. Moreover, the CAM lacks neural connections, ensuring experiments conclude before pain perception centers develop in the brain. Consequently, under European law (Directive 2010/63/EU), the CAM model poses no ethical or legal quandaries, rendering it a compelling alternative to conventional animal testing methodologies.

### Cell viability assays

MCC cells were seeded in 96-well plates in growing conditions at a density of 1000 (MCC 13 and MCC 14/2 cells), 2000 (MCC 26) or 5000 (MKL-1) cells/well overnight. Then inhibitors were added over a range of doses for 48 h. Cell viability was measured as the intracellular ATP content, using CellTiter-Glo^®^ Luminescent Cell Viability Assay (Promega), as indicated by the manufacturer. Luminometric changes were quantified using the Spark Multimode Microplate Reader (Tecan Trading AG, Switzerland). IC_50_ dose was estimated by using increasing concentrations of each drug and analyzing those data with GraphPad Prism software (GraphPad Software Inc., La Jolla, CA, USA).

### CREB binding assays

Cells growing exponentially at approximately 70% confluence were treated under the experimental conditions. Cell nuclei were lysate using a Nuclear extract kit (Active motif), following the manufacturer’s instructions. To detect and quantify transcription factor total and phosphorylated CREB binding capacity to its consensus DNA binding sites, an ELISA-based assay was performed using a TransAM CREB transcription factor assay kit (Active Motif, CA, USA), following the manufacturer’s instructions. Finally, absorbance was read on a Spark Multimode Microplate Reader (Tecan Trading AG at 450 nm with an optimal reference wavelength of 655 nm. Plate was blanked using the blank wells.

### Western blot

Cells growing exponentially at approximately 70% confluence were starved overnight and treated under the desired conditions. Cells were lysed with RIPA buffer (Sigma) supplemented with phosphatase and protease inhibitors (Roche, Germany). Whole cell lysates were subjected to acrylamide SDS-PAGE, using standard procedures, then were transferred onto a nitrocellulose support membrane (Amersham Protran, GE Healthcare life science, Germany) and western blotted. All primary antibodies were diluted 1/1000 unless otherwise stated, and all secondary antibodies were diluted 1/5000. The following antibodies were used: anti-α-Tubulin (Santa Cruz biotechnology, Ref. 23948), anti-phospho-CREB (S133) (Cell Signaling, Ref. 9198), anti-CREB (Cell Signaling, Ref. 9104), anti-phospho-p44/p42MAPK (ERK1/2) (T202/Y204) (Cell Signaling, Ref. 4370), anti-p44/p42MAPK (ERK1/2) (Cell Signaling, Ref. 4695), anti-Phospho-PKA Substrate (RRXS*/T*) Cell signaling, Ref, 9624). Secondary antibodies used; goat anti-mouse IgG DyLight TM800 (Invitrogen, Ref. SA5-10036) and goat anti-rabbit IgG DylightTM800 (Invitrogen, Ref. 35569). Signals were visualized and recorded with an Odyssey Infrared Imaging scanner (LI-COR biosciences, NE, USA). Immunoblot densitometry analysis on every band was calculated using Image Studio Software (LI-COR biosciences). Phosphorylation and total protein densitometry values were normalized to α-Tubulin signal.

### RNA Extraction

Total RNA from culture cells was extracted using Trizol reagent (Invitrogen) and its concentration was determined using a Nanodrop 2000 spectrophotometer (Thermo Scientific, IL, USA). The RNA Integrity Number (RIN) was determined using a Bioanalyzer (Agilent Technologies), and only samples with a RIN value greater than 8 were selected for further processing..

### RT-PCR and quantitative PCR

cDNA synthesis was performed using the SuperScript IV Reverse Transcriptase (Invitrogen). cDNA was amplified using the Power SYBR™ Green PCR Master Mix (Applied Biosystems) in a 7300 Fast Real-Time PCR System (Applied Biosystems). Specific oligos were designed using Primer-Blast (NCBI; see genes and detailed sequences in Supplementary Table S2). ACTB expression was used to normalize values. Gene expression changes were determined using 2^(–ΔΔCt)^ formula. A melting curve was generated for every run to confirm assay specificity.

### RNA Next Generation Sequencing

#### mRNA-Seq Library Preparation and Sequencing

The quality and quantity of total RNA samples were assessed using the Qubit RNA HS Assay (Life Technologies) and the RNA 6000 Nano Assay on a Bioanalyzer 2100 (Agilent). The RNASeq libraries were prepared according to the TruSeq Stranded mRNA LT Sample Prep Kit protocol (Illumina). In summary, 500 ng of total RNA was enriched for the polyA mRNA fraction and fragmented using divalent metal cations. Illumina platform-compatible adaptors with Unique Dual Indexes and Unique Molecular Identifiers (Integrated DNA Technologies) were ligated to the cDNA. The final library was validated on an Agilent 2100 Bioanalyzer using the DNA 7500 assay (Agilent). The libraries were sequenced on either the HiSeq4000 (Illumina) or NovaSeq 6000 (Illumina) platforms in paired-end mode with read lengths of 2×76bp for the HiSeq 4000 or 2×51bp for the NovaSeq 6000, following the manufacturer’s protocol for dual indexing. Image analysis, base calling, and quality scoring of the run were performed using the manufacturer’s software, Real Time Analysis (RTA 2.7.7 for HiSeq 4000 and RTA 3.3.3 for NovaSeq 6000), followed by the generation of FASTQ sequence files.

#### RNA-seq data processing and analysis

RNA-seq reads were mapped against the Homo sapiens reference genome (GRCh38) using STAR/2.5.3a(23) with ENCODE parameters. Gene quantification (gencode.v29) was performed using RSEM/1.3.0 with default parameters (24). Differential expression analysis was done with the DESeq2 R Package using the rlog tranformation for PCA and heatmap plots(25). Functional enrichment of the differentially expressed genes (Padj<0.05) was performed with g:Profiler(26). Enrichment Analysis (GSEA) tool, as is described elsewhere(27).

#### Patient samples

A total of 60 formalin-fixed, paraffin-embedded tissue RNA samples were analyzed. Of these 49 MCC and 11 epidermoid tumor cases used as controls (Supplementary Table S3). The samples were collected via the biobanks of Hospital Universitario Marqués de Valdecilla, Santander Spain (Ethics committee Approval Number 2019/219), Instituto Valenciano de Oncología, Valencia Spain (Ethics committee Approval Number 2021/11) and Fundación Jiménez-Díaz, Madrid Spain (Ethics committee Approval Number PIC_047-24_FJD). All the processes were approved and conducted in adherence with the specific recommendations of the Comités Eticos de Investigación clínica. This study was conducted in accordance with the Declaration of Helsinki. All patients gave written informed consent to be included in this study.

#### Immunohistochemistry

MCC cases were characterized using tissue microarrays (TMA) as described in(5). Briefly, 0.6-mm cylindrical cores were collected from each FFPE donor block using the TMA-I manual tissue arrayer (Beecher Instruments, Sun Prairie, WI). Cores were then arranged in a new paraffin block for the TMA. TMA slides were stained using the Avidin–Biotin–Immunoperoxidase technique (LSAB; Dako, Glostrup, Denmark). Antigens were retrieved by incubating the samples with citrate buffer at pH 6.0 and heating in an autoclave (3 min, 1.5 atm). Diaminobenzidine was used as a chromogen and sections were counterstained with hematoxylin. MCC samples were stained alongside appropriate controls with anti-MCPyV: CM2B4 (Clone cm2b4, Clone 7jul, Santa Cruz, USA) and anti-Phospho-CREB (Ser 133-87G3; Cell Signaling, USA). Evaluation and scoring were performed independently by two pathologists. The results were expressed according to semiquantitative criteria as follows: 0: no reactive cells; 1+: <10% reactive cells; 2+: 10-50% reactive cells and 3+: >50% reactive cells. MCC tumors were considered positive when they showed more than 10% reactive tumor cells.

#### NanoString gene expression assay

Total RNA isolation was performed on formalin-fixed, paraffin-embedded skin samples using an RNeasy FFPE Kit (Qiagen, Hilden, Germany) according to the manufacturer’s instructions. We used an nCounter Custom CodeSet Design in conjunction with the nCounter Flex Analysis System (NanoString Technologies, Seattle, WA). Gene expression values were normalized with respect to five housekeeping genes. The data were analyzed by nSolverTM Analysis Software 4.0 (NanoString Technologies) using the nCounter Advanced Analysis (version 2.0.134). Raw data were normalized using internal negative and positive controls. Hierarchical cluster analysis was performed using R 3.6.1 (package pheatmap, https://www.R-project.org, R Foundation for Statistical Computing, Vienna, Austria).

#### Statistical analyses

Unless otherwise specified, all experiments were done independently in triplicate and all numerical data were summarized as the mean ± SEM (standard error of the mean) using GraphPad Prism software. Each global mean was compared using unpaired Student’s t-test (α = 0.05) or one-way ANOVA were appropriated, as described in each figure legend.

## RESULTS

### Activated CREB is essential for MCC cell proliferation and tumor development

To study the biological role of CREB we first used 2D cultures of a panel of UV+ (MCC14/2, MCC13 and MCC26) and MCP+ (MKL-1) MCC cell lines. These, were incubated with increasing concentrations of 666-15, a specific CREB inhibitor that blocks CREB-transcriptional activity (CREBi hereon) and H89, a compound that impairs the activity of direct CREB-phosphorylating kinases like PKA (cAMP signaling) or CAMKII (Supplementary figure S1A-B). Incubation with CREBi highly reduced proliferation in all MCC cells tested (>95% reduction at 1µM), but H89 displayed more heterogeneous anti-proliferative effects, that ranged from MKL-1 (80% reduction), to MCC13 (35%), MCC26 (<10%) and MCC14/2 cells (<5%), at 10 µM (Figure 1A and Supplementary figure S1C). Mechanistically, CREBi impaired specific phosphorylated CREB (P-CREB) binding to its cognate DNA element in MCC14/2 (UV+) and in MKL-1 cells (MCP+) representative MCC-type cells, but H89 only reduced P-CREB binding in MKL-1 cells (Figure 1B).

**Figure 1.**
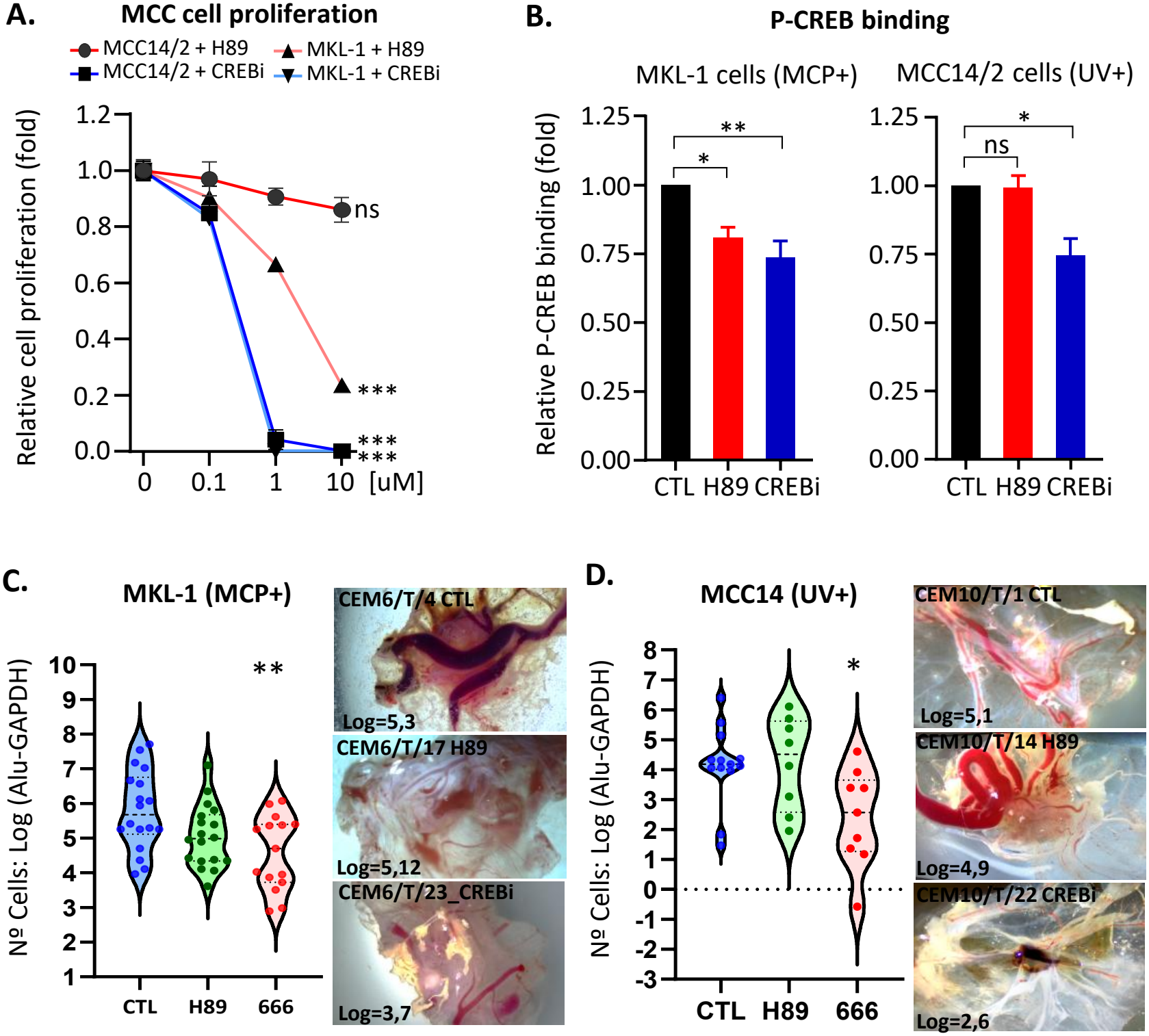
Activated CREB is essential for MCC cell proliferation and tumor development. **(A)** Proliferation of MCC 14/2 (UV+) and MKL-1 (MCP+) cells incubated with the indicated concentrations of H89 and 666-15 (CREBi) for 24h. Data shows mean ± SEM. (n=6). **(B)** ELISA-based assay showing phosphorylated CREB bound to its specific DNA-binding sequence in cells incubated 3h. with H89 and 666-15 at the indicated concentrations. Data are mean ± SEM. vs. untreated control (CTL) (n=3). (C-D) Pharmacological CREB inhibition effects on primary tumor cell content (Log Alu/GAPDH ratio) in MKL-1-(C) and MCC14/2-derived (D) primary tumors, in CAM assays treated with H89 or 666-15 (CREBi). Representative images of grafts are shown. Data show individual and mean data. Student’s t-test vs. untreated (CTL). All data show Student’s t-test values as follows: * p<0.05, ** p<0.01 and *** p<0.001.

*In vivo*, xenografts of MKL-1 (MCP+) and MCC14/2 (UV+) cells in a chicken embryo CAM model for tumour development, produced primary tumors (Figure 1C-D). In this setting, incubation of MCP+ and UV+ tumors with CREBi but not with H89, significantly reduced primary tumor cell content, as assessed by quantification of human tumor cells (Log Alu/GAPDH), (Figure 1C-D).

### Shared transcriptomics between MCP+ and UV+ MCC cells identify potential transforming effectors and neuroendocrine markers controlled by CREB

To better understand the molecular mechanisms associated to CREB activities in MCC, we decided to study CREB-dependent transcriptomics in a comparative fashion between MCP+ and UV+ MCC cells. To this end, we used forskolin (FSK hereon), an adenylyl cyclase activator to generate cAMP downstream signaling resulting in CREB activation. To limit method-specific effects, CREB activity was blocked with two independent approaches: 1) Pharmacologically, using MCP+ cells incubated with vehicle (CTL) or CREBi (666–15), and 2) genetically, using UV+ cells stably transduced with doxycycline-inducible shRNAs against CREB1 (shCREB) or a control (shCTL) (Supplementary Figure S1D). By intersecting the results of both approaches, we aimed at identifying genes that depend on CREB regardless of MCC type and of the strategy used to inhibit it. In line with this, CREB knockdown reduced the proliferation of MCC14/2 and MCC13 cells in 2D cultures compared with control cells (Supplementary Figure S1E). A fully analyzed CREB transcriptomic dataset is included in Supplementary Table S4. In first place, FSK elicited significant transcriptional changes almost in 1000 genes (padj<0.01) with comparable expression patterns between MCP+ and UV+ MCC cells. Of these and to serve as examples, FSK inhibited the expression of *LAD1* and *CNN2*. The former has been shown to contribute to increase the stability of the epithelial layer association in the skin, whereas the latter plays a role in Ca^2+^ signaling and cell adhesion via actin microfilaments. On the other hand, FSK up-regulated *CGA* that encodes the alpha chain of chorionic gonadotropin (CG), luteinizing hormone (LH), follicle stimulating hormone (FSH), and thyroid stimulating hormones (TSH) or *SSTR2,* an acting GPCR involved in NE tumors (Supplementary Figure S2A and table S4.). Next, we aimed to investigate highly significant CREB target genes which expression follows a similar pattern (up or - downregulated) in MCP+ and in UV+ MCC cells incubated with FSK. This rendered a total of 79 significant genes (padj<0.01; Supplementary Tables S5, S6), amongst which, those with highest significant alterations are shown in Figure 2A. Specific Heatmaps showing the most significant CREB-regulated transcriptomes only in MCP+ or in UV+ MCC cells are shown in Supplementary Figure S2B-C. To explain but a few, CREB blocked the expression of *RUNX1T1 (ETO)* that encodes a co-transcription factor, highly translocated in myeloid malignancies and implicated in the regulation of stem cell differentiation. On the other hand, CREB positively regulated *SSTR2* (see above) a receptor for somatostatins which are involved in the regulation of multiple secreted proteins, with implications in neurotransmission, secretion and cell proliferation (Figure 2A and Supplementary Figure S2D-F). This result prompted us to specifically search for NE genes that, upon FSK addition, were regulated by CREB in MCC cells and found that it positively regulated the expression of *CHGA*, *CHGB*, *SYP*, *VIP* and *SSTR2,* and negatively regulated *NEFM* (Figure 2B).

**Figure 2.**
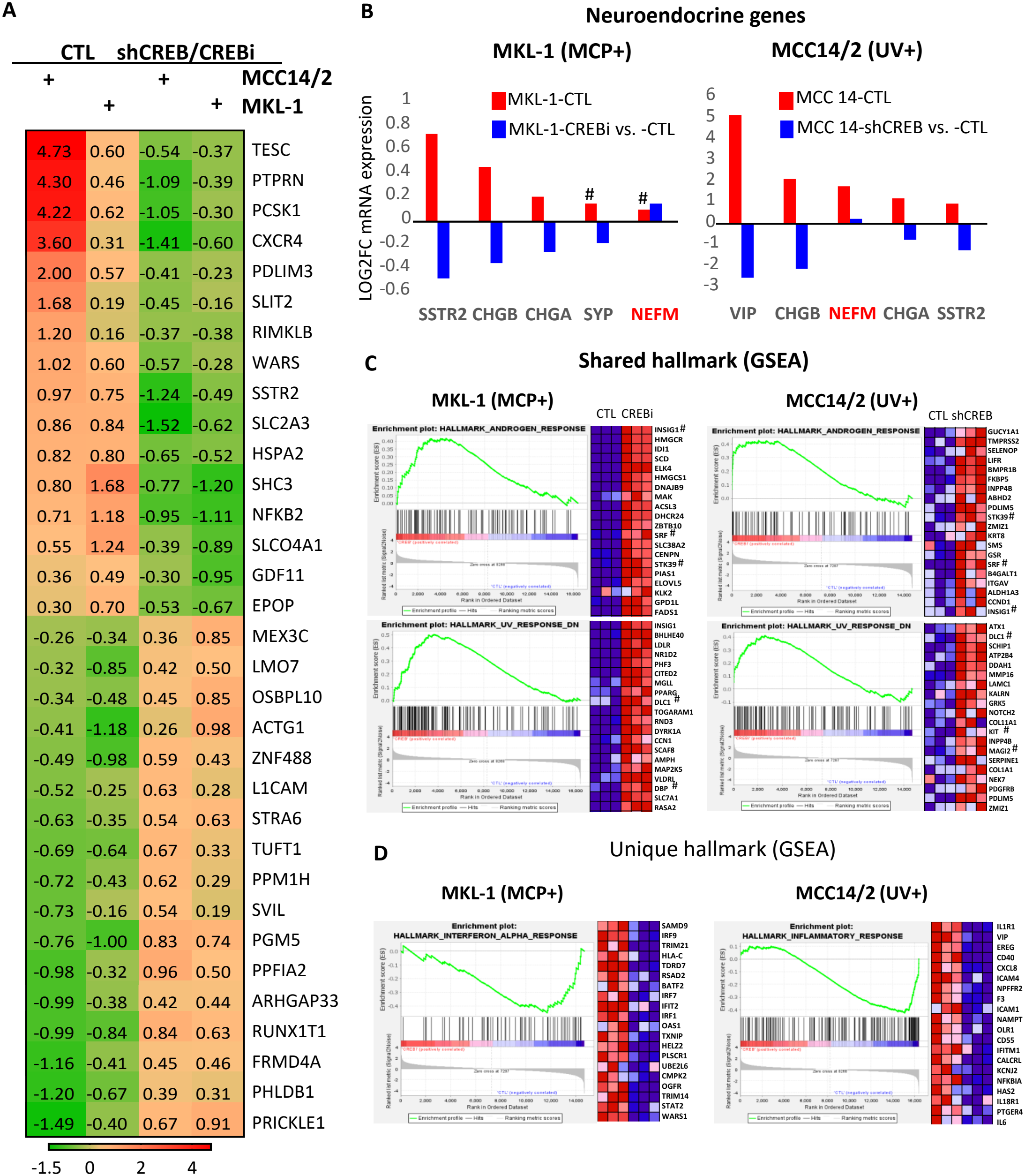
Shared transcriptomics between MCP+ and UV+ MCC cells identify potential transforming effectors and neuroendocrine markers controlled by CREB. **(A)** Supervised clustering analysis of differentially expressed genes in control (CTL; shCTL or vehicle) vs CREB impaired (shCREB or CREBi) MCC cells ((MCC 14/2 (UV+) and MKL-1 (MCP+) respectively). Each column correspond to a specific data set (N=3). Data shows differentially expressed genes with positive (red) or negative (green) log2FC gene expression values in forskolin vs. vehicle treated cells with a padj < 0.01 in each case. **(B)** log2FC neuroendocrine gene expression values in forskolin vs. vehicle treated MCC cells in the indicated gene sets as explained above padj<0.05 except when indicated with # (padj=0.09). **(C-D)** Selected enriched GSEA Hallmarks (NOM p-val<0.05) in MCP+ (left) and UV+ (right) cells analyzed from the databases described above. Heatmaps show the 20 most significant differentially expressed genes upregulated (red) or downregulated (blue) by CREB. # indicates specific CREB-target genes shared among different MCC cells within the same Hallmark.

To explore the malignant activities associated to the CREB-dependent transcriptome, we performed a Gene Set Enrichment Analysis (GSEA) focused on cancer hallmarks (Supplementary Table S7). CREB blockage displayed significanlyt enriched specific hallmarks like the Androgen_Response (AR_MCC) and UV_response_Downregulation (UV_down_MCC) datasets, shared between both MCC cell subtypes (Figure 2C). These datasets showed conjoined up-regulation, in cells with impaired CREB activity, of genes like *INSIG1 (*Cholesterol metabolism, lipogenesis, and glucose homeostasis*), SRF* (a TF implicated in development, morphogenesis and cell migration), *STK39* (cellular stress) in the case of AR_MCC or *DCL1* (Cell adhesion and migration), *KIT* (a RTK implicated in proliferation, survival and stemness maintenance), *DBP* (circadian rhythm) or *MAGI2* (neurotransmission and cell adhesion) in UV_down_MCC. On the contrary control cells (CTL) displayed enriched hallmark datasets related to inflammation like for example IFN_alpha_Response (MCP+ cells) or Inflammatory_Response (UV+ cells). In these and compared to control cells (CTL), CREB inactivation elicited downregulated the expression of genes like *IRF9/1/7* (Interferon Regulatory factors 9, 7 and 1) in MCP+ cells, and *IL1R1* (Interleukin 1 Receptor 1)*, VIP* (Vasointestinal Peptide) or *IL6* (Interleukin 6), but to name a few, in UV+ MCC cells (Figure 2D).

### CREB activity downstream EGFR and FGFR in UV+ MCC cells

EGFR and FGFR families of membrane receptors with intrinsic tyrosine kinase activity (RTKs) are upstream activators of CREB and display frequent genomics alterations (SNVs) within all members of each family, particularly in UV+ MCC cases (Supplementary Figure S3A). To explore their potential roles in MCC, we incubated a panel of MCC cells with family specific pan-inhibitors targeting EGFRs (EGFRi hereon) and FGFRs (FGFRi), alongside a multiple RTK inhibitor (RTKi) or a common RTK downstream signaling effector like MEK (MEKi), an essential RTK/RAS signaling effector leading to CREB activation.. The results show high anti-MCC activities of EGFRi and FGFRi with a IC_50_ <5µM in all cells tested. On the other hand, treatment with RTKi and MEKi showed a more heterogeneous cellular response with increased IC_50_ values (Figure 3A). Incubation with EGFRi and FGFRi impaired CREB-mediated transcriptional activation in a reporter assay in HEK293 cells and also CREB and ERK phosphorylation elicited upon incubation of UV+ cells with EGF or FGF ligands respectively (Supplementary Figures 3B-C). In this line of evidence, blockage of EGFR and FGFR activities also impaired P-CREB-binding to its cognate DNA element, thus indicating their ability to effectively block CREB transcriptional activity in UV+ but not in MCP+ cells (Figure 3B). To gain further knowledge on the potential role of EGFR and FGFR RTKs in MCCs, we decided to study the transcriptional changes provoked by the ligands EGF and FGF. Incubation of MCP+ cells with EGF and FGF rendered a poor transcriptional response (not shown) but in UV+ cells triggered highly dynamic changes in transcription which were comparable with that elicited by FSK. In this regard and with respect to controls, FSK significantly and specifically regulated 2923 genes with EGF and FGF regulating 1606 and 576 genes respectively (all padj<0.05). Moreover, up to 995 genes were similarly regulated by FSK, EGF and FGF (Supplementary Tables S8-9). To provide a biological interpretation of our genomic results, we performed a GSEA_KEGG analysis of FSK, EGF and FGF transcriptomes. A number of significant and positively enriched KEGG gene sets were found shared in all conditions, for instance: apoptosis (i.e. commonly upregulated *IL1R1* or *IRAK2* expression), pancreatic cancer (i.e. *EGFR* or *TGFA*) or cytokine_cytokine_receptor_interaction (i.e. *CXCR4* or *CXCL6 & 8*). Other significant KEGG gene sets identified were JAK_STAT_Signalling_Pathway (shared by EGF and FGF) or pathways_in_cancer (FSK only), T_cell_receptor_signal._pathway (EGF only) and Small_Cell_Lung_Cancer (FGF only) (Figure 3C and Supplementary table S10). Incubation of UV+ cells with EGF significantly activated the individual expression of NE markers and keratins like *CHGA, NEFM, SYP* or *KRT8* and *KRT18* (this also by FGF). In addition, EGF also up-regulated the master transcription factors *SOX 9* and *MYC* and the RTKs *EGFR*, *FGFR1* (this also by FGF), and *FGFR4* and down-regulated *ATOH1, SOX2 and ERBB3* (Supplementary Figure S3D).

**Figure 3.**
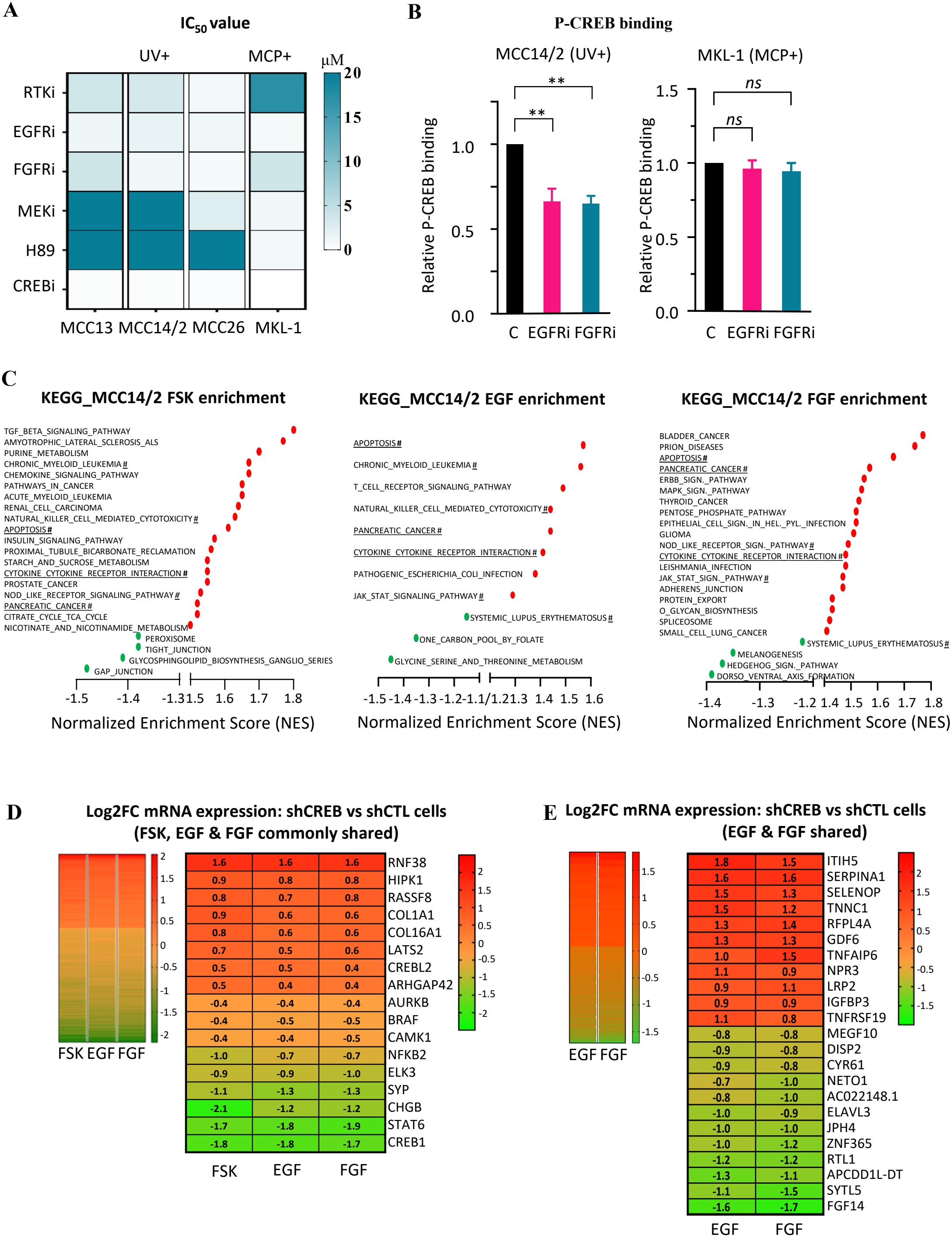
CREB is a transcriptional effector of EGFR and FGFR in UV+ MCC cells. **(A)** IC_50_ values ranging from 0 (white) to 20µM (dark green) in MCP+ (MKL-1) and UV+ (MCC14/2, MCC13 and MCC26) MCC cells. Cells were incubated for 48 hrs. with vehicle or increasing concentrations of the following inhibitor: RTKi (Ponatinib), EGFRi (dacomitinib), FGFRi (Infigratinib), MEKi (selumetinib, AZD6244), H89, and CREBi (666–15), (n=6). **(B)** ELISA-based assay showing phosphorylated CREB bound to specific DNA-binding sequence in MCC 14/2 and MKL-1 cells incubated with control (C) or the indicated inhibitors (10 µM; 6h). Data are mean ± SEM. Student’s t-test: * p<0.05, ** p<0.01 and *** p<0.001 vs. NTC (n=4). **(C)** Normalized Enriched Score (NES) of significant GSEA KEGG gene-sets (NOM p-val<0.05) in UV+ MCC cells incubated with vehicle vs forskolin (FSK; 10 µM), EGF or FGF (N=3; 10ng/ml each)). **(D-E)** Supervised clustering analysis of the most significant 200 differentially expressed genes in shCREB1 vs. control (shCTL) MCC14/2 UV+ cells shared between FSK, EGF and FGF (D-left) or by EGF and FGF (E-left). Figure also details the most significant hits shared between the experimental conditions described above (D-right and E-right). Data show specific log2FC expression in CREB deficient cells ranging from -2 (green; Positively regulated by CREB) to +2.5 Log2FC (Negatively regulated by CREB), all with a padj<0.01. N=3.

To detect specific CREB target genes in UV+ MCC cells, we performed a comparative mRNA-seq study on CREB knocked-down (shCREB) versus control (shCTL) MCC14/2 cells incubated with FSK, EGF and FGF (see analyzed data in Supplementary table S4). We decided to focus on those CREB target genes which expression was similarly regulated in cells incubated with FKS, EGF and FGF (862 up-regulated and 938 down-regulated) or with EGF and FGF (1062 up-regulated and 1150 down-regulated) (Figure 3D-E and Supplementary Figure S3E). Amongst the most significant hits and to name but a few, we detected CREB positively regulated genes like: *STAT6* (an anti-apoptotic STAT family member linked to IL4), *CAMK1* (Ca2+/calmodulin dependent kinase implicated in differentiation and actin organization), *AURKB* (a serine/threonine-protein kinase essential for cellular mitosis), commonly found in FSK, EGF and FGF. Also *FGF14* (member of the FGF family) was detected in EGF and FGF treated cells; On the other hand, CREB negatively regulated: *LATS2* ( a S/T kinase suppressor of YAP)*, RASSF8* (Ras-associated tumour suppressor)*, RNF38* (an E3 ubiquitin-protein ligase for TP53), in FSK, EGF and FGF and *ITIH5* (extracellular matrix stabilization/tumour suppressor), in EGF and FGF. A validation gene panel performed in MCC13 cells is shown in Supplementary Figure S3F.

### Human specimens studied in a CREB context reveal a transforming-neuroendocrine MCC phenotype with differential expression of *RUNX1T1* and *AURKB*

To characterize and study human MCC cases in a CREB context, we designed a customized Nanostring panel to comparatively quantify the mRNA expression of highly significant CREB target genes. These were selected amongst those identified within our previous data including 7 NE genes frequently expressed in MCCs (Figure 2 and Supplementary Table S11). In parallel, we collected a cohort of samples from 11 epidermoid tumor cases and 49 MCC cases with associated clinical data. Of the latter, 57.14% (28/49) were MCP+ and 39.6% (19/48) were P-CREB positive as assessed by IHQ; one case could not be reliably evaluated for P-CREB immunostaining and was therefore excluded from this comparison. The average age of the MCC patients was 77 years, and 45% of the study population was male (Supplementary Table S3).

In these settings, we first performed a comparison between MCC and Epidermoid tumour cases: MCCs displayed a significant enriched expression of genes with NE (*CHGA, SYP, SSTR2* or *PSCK1*), cell adhesion (*L1CAM, NEFM, PPFIA2* or *SHC3*), differentiation (*FGF14, RUNX1T1 (ETO)*) and cellular proliferation activities (*ARID3A* or *AURKB*). On the other hand, MCCs showed downregulated expression of tumor suppressors (*LATS2, RASFF8*), genes with anti-dissemination properties (*COL16A1, ITIH5*), transcriptional regulators (*NFKB2, FOS, STAT6 or PRICLE1*), cellular kinases (*PDGFRB, PRKCD* or *PRKG1*) and CREB regulators like (*CREBL2 or CAMK1*), (Figure 4A-B and Supplementary Table S12).

**Figure 4.**
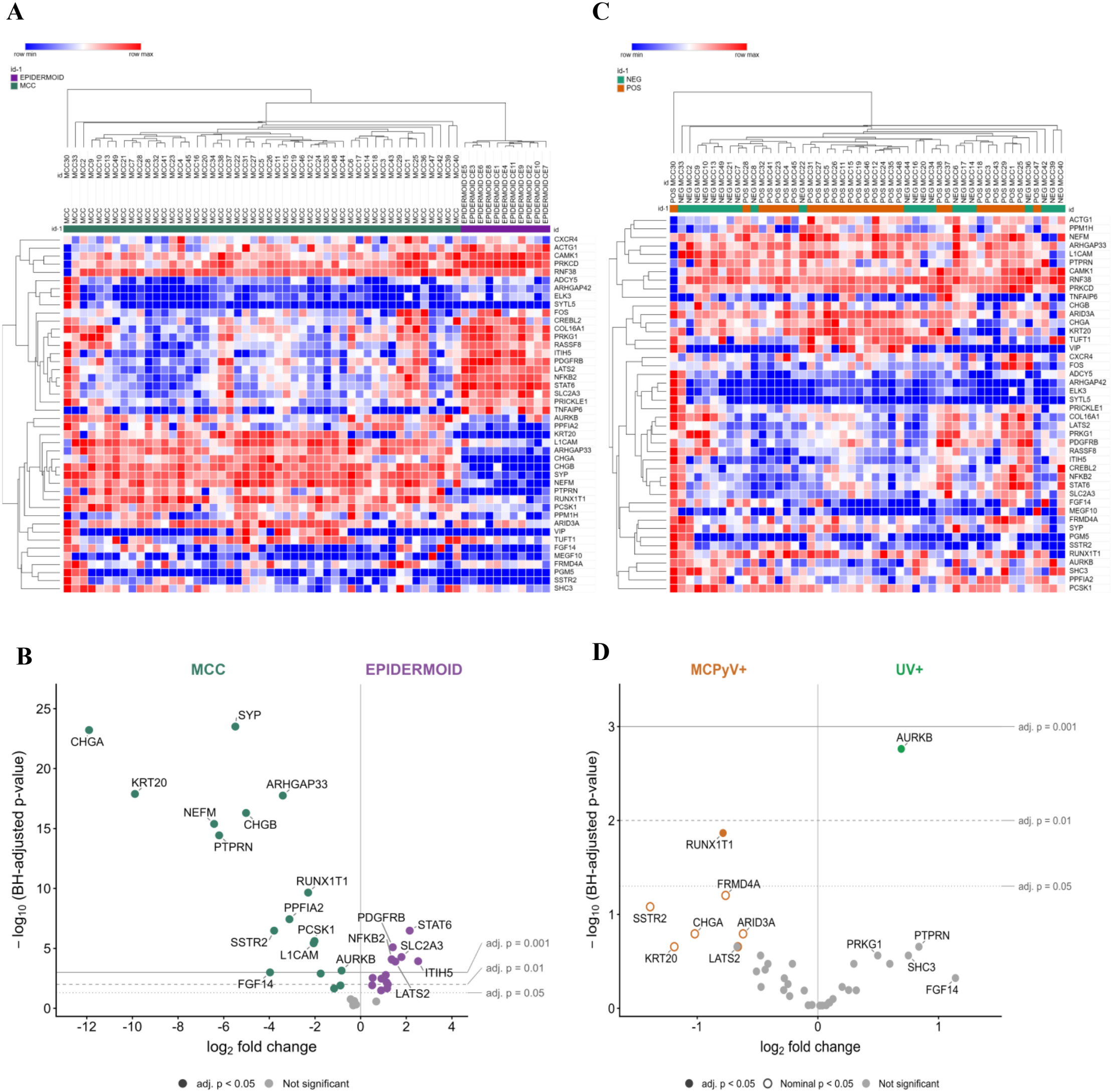
Molecular characterization of human MCC cases under a CREB perspective reveals a robust transforming neuroendocrine MCC phenotype with differential expression of RUNX1T1 and AURKB. **(A-B)** Unsupervised clustering analysis and heatmap showing NanoString-based gene expression profiling with upregulated (red) or downregulated (blue) genes in samples compared as follows: A) MCC cases (N=49, green) vs. epidermoid tumors (N=11, purple), and (**C)** MCP+ (N=28, orange) vs. UV+ cases (N=21, green). Volcano map showing distribution of significant heats across the indicated comparisons as above. Thresholds indicating significant padj values are indicated with grey bars. X axis show data correspond to normalized Log2FC mRNA expression of each gene in specific comparisons. (**B)** epidermoid (positive values) vs. MCC (negative values) or **(D)** UV+ (positive values) vs. MCP+ (negative values). Y axis show -Log10(pvalue) of each gene in the comparisons described above.

Differential transcriptomic analyses between and MCP+ and UV+ MCC cases showed an homogeneous transcriptomic landscape with a reduced number of differentially expressed genes. However, whereas *AURKB* (involved in the control of mitosis) was a significant target in UV + MCC cases, a transcriptional co-repressor with important implications in hematopoietic malignancies and lineage differentiation like *RUNX1T1 (ETO),* was significantly increased in MCP+ specimens. Interestingly, a number of non-significant but highly ranked hits were upregulated in MCP+ cases like the NE *SSTR2, CHGA* and *KRT20* or the antioncogene *LATS2*. Finally, *NEFM* (neurofilament) a MCC_CREB repressed gene in our previous analysis in MCC cells, was found differentially expressed in P-CREB negative vs. P-CREB positive cases (Figures 4C-D and Supplementary Figure S4).

## DISCUSSION

Understanding the molecular nature of a deadly type of cancer such as MCC is key to developing more effective approaches for diagnosis and targeted therapy. MCCs are highly heterogeneous malignancies with different molecular etiologies, alternative biological behaviors and derived from still unknown cellular origins. In this setting, this work focuses on the biological and molecular features associated with the transcription factor CREB, a malignant mechanism shared between MCP+ and UV+ MCCs with poorer prognoses(5). In vivo, CREB exerted potent transforming activities towards the development of primary MCC tumors, consistent with its previously reported role as an independent adverse prognostic biomarker in MCC (5). Acting downstream AC/cAMP, EGFR or FGFR, CREB orchestrated the differential expression of a series of effectors, to confer MCCs with increased malignant abilities and acquire a NE phenotype.

In such context, as part of the MCC biology, the molecular mechanisms controlling the acquisition of a NE phenotype can be key contributors to the aggressive biology of MCCs. Here, we identified a series of NE markers that are positively (*CHGA, CHGB, SYP, VIP, SSTR2*) or negatively (*NEFM*) regulated by CREB in MCC cells. Some of these, have already been identified or predicted as CREB target genes with a CREB binding site in their promoters like *CHGA, CHGB* or *SSTR2* albeit in different cellular contexts (28–30). Thus, it is possible that activated CREB can control the expression and activity of specific NE markers as part of its role in the biology of MCCs. Alongside CREB, ATOH1 is a member of the bHLH family of transcription factors that activates E box-dependent transcription in collaboration with TCF3/E47 and conferred a NE phenotype and a human-like transcriptomic landscape to MCC tumors generated in mice(31,32). Since these transcription factors bind different DNA elements, it is possible that they can cooperate or constitute alternative mechanisms to control the expression of NE markers in MCCs. In second place and from a molecular perspective, despite mayor genomic differences observed between MCP+ and UV+ MCCs, we recently identified CREB and STAT3 as commonly deregulated transcription factors(5). Focusing on CREB, we studied its malignant contributions to MCC tumor development and found that control cells developed fast-growing primary tumors which were blocked upon, pharmacological inhibition of CREB. In search of specific CREB effectors, we performed a comparative transcriptomic approach under multiple experimental settings. The design was set-up to enable the identification of robust CREB transcriptional hits, regardless MCC cell etiologies or the approach used to block CREB activity (pharmacological or genetic) in response to FSK. A general interpretation using GSEA-hallmark analyses identified CREB positively regulating inflammation and negatively regulating genes in the UV_response_Downregulation (UV_down) dataset. This result could be expected in UV+ MCC cells, but MCP+ cells lacking a UV mutational signature, used CREB activity to match this transcriptomic feature already described in UV exposed cells. These data provide further evidence to explain how MCCs from different etiologies can trigger common malignant mechanisms like for example the expression and activity of CREB itself, CXCR4, NFKB or RUNX1T1 and potentially could be used to improve molecular diagnostics and/or serve as hits for targeted therapies. In this line of evidence, *EGFR* and *FGFR* are two gene families of RTKs that are frequently altered (mostly in UV+ cases) and also expressed (themselves and their ligands) in MCCs (5,33,34). We tested specific pan-EGFR and -FGFR inhibitors in MCC cells and show that they exert a good anti-MCC activity. Comparing MCC cells from different etiologies, we show their effect was associated with CREB transcriptional blockage only in UV+ MCC cells. Aligned with this observation the RTK ligands EGF and FGF only triggered significant gene expression in UV + MCC cells. The gene sets associated to EGF and FGF highlighted a malignant transcriptome which genes are implicated in apoptosis, pancreatic cancer or cytokine signaling including JAK/STAT to explain how deregulated EGFR and FGFR can contribute to MCC.

We challenged the clinical relevance of our findings by designing a custom panel of CREB target genes which was tested in a cohort of MCC cases specimens with associated clinical data that we compared with epidermoid cases, a less malignant entity. Amongst the selected CREB-target genes we chose a combination of: 1) neuroendocrine, 2) regulated similarly by cAMP/CREB in MCP+ and UV MCC cells and 3) commonly regulated by FSK, EGF and FGF in UV+ MCC cells. Under this perspective, MCCs displayed significant deregulated expression of NE markers, transcriptional oncogenes like *RUNX1T1 (ETO*) or *ARID3A* and actionable signaling oncogenes like *SSTR2* and *AURKB*. These can potentially explain specific MCC features like for example the transcriptional switch that can lead a precursor MCC cell to acquire a NE phenotype as well as the highly proliferative cellular indexes in MCC lesions. Also, MCCs displayed reduced expression of tumor suppressors, like *RASFF8* (that maintains adherens junctions in epithelial cells) and *LATS2* (a negative regulator of the Hippo pathway), ECM-related (*ITIH5* and *COL16A1*) or CREB-associated genes like *CREBL2, FOS* or *CAMK1.* Indeed, these can also confer important biological advantages to develop aggressive MCC tumors. The comparison of CREB hits between MCP+ and UV+ cases rendered a few differences which is aligned with our experimental design that aimed at identifying CREB hits shared between MCP+ and UV+ MCCs. On the one hand, MCP+ cases displayed significant expression of *RUNX1T1* accompanied by a close to significant expression of NE markers and *LATS2* (a YAP inhibitor). These data can be interpreted with *RUNX1T1* (*ETO*) participating in the acquisition of a NE phenotype and can be aligned with the recent detection of MCP+ cases displaying an enhanced NE marker expression(35). Interestingly, LATS2 blocks YAP which activity inversely correlates with the NE gene expression in MCCs(14) and hence represent an example of a potential crosstalk between CREB and YAP oncogenic activities. On the other hand, UV+ cases showed upregulated expression of the mitotic Ser/Thr kinase AURKB. This kinase, controls late mitosis and can explain the elevated proliferation index observed in all MCCs and in UV+ MCCs in particular(35). Moreover, an excessive proliferation index is a marker of aggressiveness which is intrinsic to the deadly biology of MCCs and is now subject of important clinical research in the field(36). In addition, AURKB is an actionable oncologic target, that has already been detected as a distinctive malignant mechanisms in other aggressive NE cancers like SCLC(37).Moreover, a recent high-throughput and RNAi screening study identified AURKB as a critical MCC dependency in both virus-positive and virus-negative MCC models, where the AURKB inhibitor AZD2811 reduced tumor growth in vivo in both subtypes(38). Although AURKB still requires further functional characterization in MCC, it can constitute a specific target for targeted therapy of metastatic MCCs.

In summary, we characterized the transcriptomic profile of MCCs studied in the context of CREB activity. MCCs can activate CREB by multiple mechanisms that include but are not restricted to cAMP production as well as EGFR and FGFR (the latter only in UV+ MCC cells). CREB can control the expression of NE markers and regulates malignant transcription to explain the aggressive behavior of MCC tumors from any etiology. As part of our findings, we identified *RUNX1T1* and *AURKB* as important CREB target genes which roles can now start being explored. Alongside, AURKB, EGFR and FGFR are potential targets for targeted therapy of MCCs.

## Supporting information

PA_Ruso-Julve_Supplementary files

## DECLARATIONS

### ETHICS APPROVAL AND CONSENT TO PARTICIPATE

All human samples were collected via the biobanks of Hospital Universitario Marqués de Valdecilla, Santander Spain (Ethics committee Approval Number 2019/219), Instituto Valenciano de Oncología, Valencia Spain (Ethics committee Approval Number 2021/11) and Fundación Jiménez-Díaz, Madrid Spain (Ethics committee Approval Number PIC_047-24_FJD). All the processes were approved and conducted in adherence with the specific recommendations of the Comités Eticos de Investigación clínica. This study was conducted in accordance with the Declaration of Helsinki. All patients gave written informed consent to be included in this study.

### AVAILABILITY OF DATA AND MATERIALS

Raw RNA-sequencing files generated in this study are being deposited in the NCBI Gene Expression Omnibus (GEO) and the accession number will be added to this preprint once the deposition is completed. The supplementary tables containing the fully processed and analysed datasets are not included in this preprint; they are available from the corresponding author upon reasonable request and will be made publicly available once the final peer-reviewed article is published. For detailed methods and original protocols, please contact.

## AUTHORS’ CONTRIBUTIONS

All authors have substantially contributed to this work and participated in general and specific discussions and data interpretation. Design and writing: FRJ, MCG-V and JPV, Exp. data: FR-J, VAG, RB, VA, MM-SM, NG-D, MLJG, RB, LR, RAA, JPV, transcriptomics and bioinformatics: FR-J, VAG, RB, LR, RAA, MR, LQ, AE-C, MG, IV, JPV. Clinical input and data generation; MCG-V, BLL, JT-C, JAL-G, NMM, MG, MAP y LR.

## ACKNOWLEDGEMENTS

We are very thankful to the patients included in this study and to the clinical and technical collaborators from the HUMV, IDIVAL institute and the UC whose activity has results essential for the development of this project. We would like to highlight the continuous support and trust from our local academic institutions, service personnel and the patient association LPLV. Institutional support to CNAG was provided by the Spanish Ministry of Science and Innovation through the Instituto de Salud Carlos III, and by the Generalitat de Catalunya through the Departament de Salut and the Departament de Recerca i Universitats.

## SUPPLEMENTARY FIGURES

**Supplementary Figure S1. (A)** CRE luciferase reporter activity in HEK293 cells transfected with firefly and renilla vectors and treated with the indicated concentrations of H89 and CREBi (666–15) for 24 h (n=3). Data are mean ± SEM, (n=4). **(B)** Western blot of starved MKL-1 (MCP+) and MCC 14/2 (UV+) MCC cells incubated with vehicle or forskolin (FSK, 10uM, 10 min) in the presence of H89 (10 µM) and CREBi (1 µM). Whole cell extracts were blotted using the indicated antibodies. (N=3). Anti-PKA substrate blots are representative. **(C)** Proliferation of MCC 13 and MCC 26 cells incubated with control, H89 and CREBi specific inhibitors (0.1, 1 and 10 uM, 24h). Data show relative cell proliferation vs. controls. Error bars indicateSEM,(n=6). (D) western-blot using anti-CREB and anti-tubulin in MCC 13-shCREB and MCC 14/2-shCREB UV+ MCC cells vs shControl cells (CTL), incubated with doxycycline (10 ng/ml for 48 hrs) (n=3). **(E)** Proliferation of MCC 13-shCREB and MCC 14/2-shCREB UV+ MCC cells vs shControl cells (CTL), after incubation with doxycycline (10 ng/ml for 48 hrs) (n=6). Data show individual and mean data ± SEM. Student’s t-test of shCREB vs. shCTL (control) cells,(n=15). Data are mean ± SEM. In all cases Student’s t-test indicate: * p<0.05, ** p<0.01 and *** p<0.001

**Supplementary Figure S2. (A)** Supervised clustering analysis of differentially expressed genes in UV+ (MCC14/2) and MCP+ (MKL-1) cells, treated with forskolin (3μM) vs. vehicle. (**B).** Supervised clustering analysis differentially expressed genes in MCP+ (MKL-1) MCC cells treated with forskolin (3μM). Cell were pre-incubated with vehicle or 666-15 (CREBi; 0.1 μM) for 1h hr. prior to forskolin adition to the culture media. HeatMap shows Log2 Fold Change mRNA expresión (<-0,5 & >0,5 Log2 Fold Change) and padj<0,01, see figure 1.as in A. Columns show data from 3 independent experiments. Some of the genes mentioned in the text are highlighted with red). (**C).** Supervised clustering analysis differentially expressed genes in MCC14/2-shCTL or shCREB UV+ MCC cells. Cells were pre-incubated with doxycycline for 24 hrs. prior to the addition of forskolin (3μM). In (**A), (B) and (C)** HeatMaps show Log2 Fold Change mRNA expression (Log2Fold Change between <-0.5 &>0.5 and padj <0.01). Each column represents the average of 3 different experiment sets with upregulated (red) and downregulated (blue). **(D-F)** RT-qPCR validation analysis of the mRNA expression levels of the indicated genes in UV+ (MCC14/2 and MCC13) and MCP+ (MKL-1) cells studied as explained above for the mRNa-seq analyses. Data are mean ± SEM. In all cases Student’s t-test indicate: * p<0.05, ** p<0.01 and *** p<0.001

**Supplementary Figure S3. (A)** SNVs detected in members of the EGFR and FGFR families of RTKs from those SNVs described in 64 MCC case samples analyzed in(5,39,40). **(B)** CRE luciferase reporter activity in HEK293 cells. Cell were transfected and incubated with H89 (10 µM), CREBi (666-15, 1 µM), EGFRi (Dacometinib, 10 µM) or FGFRi (Infigratinib, 10 µM) for 24 h, and then stimulated with Forskolin (10 µM, 1h). Data are mean ± SEM. Student’s t-test: * p<0.05, ** p<0.01 and *** p<0.001 vs. NTC (n= 3). **(C)** Western blot of starved MCC 14/2 cells pre-incubated with the EGFRi (10 µM, dacomitinib) or FGFRi (1 µM, infigratinib), and then stimulated with EGF (up) or FGF (down) [1 µM, 15 min]. Total cell lysates were blotted using the indicated antibodies. Representative blot. **(D)** neuroendocrine gene expression values (log2FC) in MCC14/2 (UV+) and MKL-1 (MCP+) cells incubated with vehicle or forskolin (FSK) (up), or that of Master transcription factors and members of the EGFR and FGFR families of RTKs in MCC14/2 (UV+) MCC cells incubated with vehicle vs EGF or FGF. Data correspond to the mRNA-seq datasets explained in figure 3. Padj<0.05 except when indicated: # = 0.09 and #1 = 0.06. **(E)** Venn diagram analysis of significant differentially expressed genes (padj<0.05) in CREB1 knock down and non-targeting control (NTC) MCC 14/2 cells incubated with forskolin, EGF and FGF, showing the (left) up-regulated and (right) downregulated genes compared between these conditions. **(F)** RT-qPCR analysis of the mRNA expression levels of the indicated genes in UV+ MCC13-shCTL (control) vs. -shCREB MCC cells pre-incubated for 24 hrs. with doxycycline and treated with vehicle (CTL), forskolin (FSK), EGF or FGF as in figure 3. Data are mean ± SEM. Student’s t-test: * p<0.05, ** p<0.01 and *** p<0.001 vs. NTC (n= 3).

**Supplementary Figure S4. (A)** Unsupervised clustering analysis and heatmap showing NanoString-based gene expression profiling with upregulated (red) or downregulated (blue) genes in 48 MCC case samples: P-CREB positive (N=19, green) and P-CREB negative (N=29, pink) cases; one case (MCC30) could not be reliably evaluated for P-CREB immunostaining and was excluded from this analysis. **(B)** Volcano plot showing the distribution of significant hits across the indicated comparisons. Thresholds indicating significant Padj values are indicated with grey bars. X axis show data correspond to normalized Log2FC mRNA expression of each gene in specific comparisons. Y axis show -Log10(pvalue) of each gene in the comparisons (up). Specific data of the hits with higher significance (down).

## SUPPLEMENTARY TABLES

### Supplementary Table S1. MCC cell lines overview

**Supplementary Table S2. Primer sequence of genes used in this work**. Gene ID: NCBI identification number; Ref Seq: NCBI Reference Sequence; F: forward primer sequence; R: reverse primer sequence; bp: base pair.

**Supplementary Table S3.** MCC and epidermoid case series and clinical data used in this work.

**Supplementary Table S4. Fully analyzed sets of mRNA-seq studies used in in this work.**

**Supplementary Table S5. Related to Fig 2 and Supp FigS2. Comparative Log2FC expression and padj in the following gene sets:** A) **Genes regulated by forskolin in MCC14/2-shCTL cells**: MCC14/2 + FSK (vs. Vehicle); B) **Genes regulated by forskolin in mkl-1 cells:** MKL1 + FSK (vs. Vehicle); C) **Shared hits in A) + B)**: MCC14/2 & MKL-1 + FSK (vs. Vehicle); D) **Genes regulated by CREB MCC14/2 cells treated with forskolin**: MCC14/2-shCREB vs. -shCTL + FSK; E) **Genes regulated by CREB in MKL-1 cells treated with forskolin**: MKL-1 + 666-15 vs. -Control + FSK; F) **Shared hits in D) + E)**: CREB hits in MCC14 & MKL-1 with impaired CREB expression/activity in the presence of forskolin. FSK: forskolin; shCTL: shRNA control non targeting.

**Supplementary Table S6. Shared genes data (Log2FC and padj) in figure 2.b**

**Supplementary Table S7. GSEA_hallmarks related Fig.2**

**Supplementary Table S8. Related to figure 3. Up-regulated genes in shCREB1 MCC 14/2 cells incubated with forskolin, EGF and FGF.**

**Supplementary Table S9. Related to figure 3. Down-regulated genes in shCREB1 MCC 14/2 cells incubated with forskolin, EGF and FGF.**

**Supplementary Table S10. GSEA_KEGG gene sets related to Figure 3**.

**Supplementary Table S11: Genes selected for Nanostring analysis.**

**Supplementary table S12. Related to figure 4. Nanostring analysis. Differential gene expression if case samples.**

