## Supplementary material for "CREB induces a transforming-neuroendocrine molecular landscape to promote merkel cell carcinoma development": PA_Ruso-Julve_Supplementary files

### Supplementary Figure S1 (Related to Figure 1).

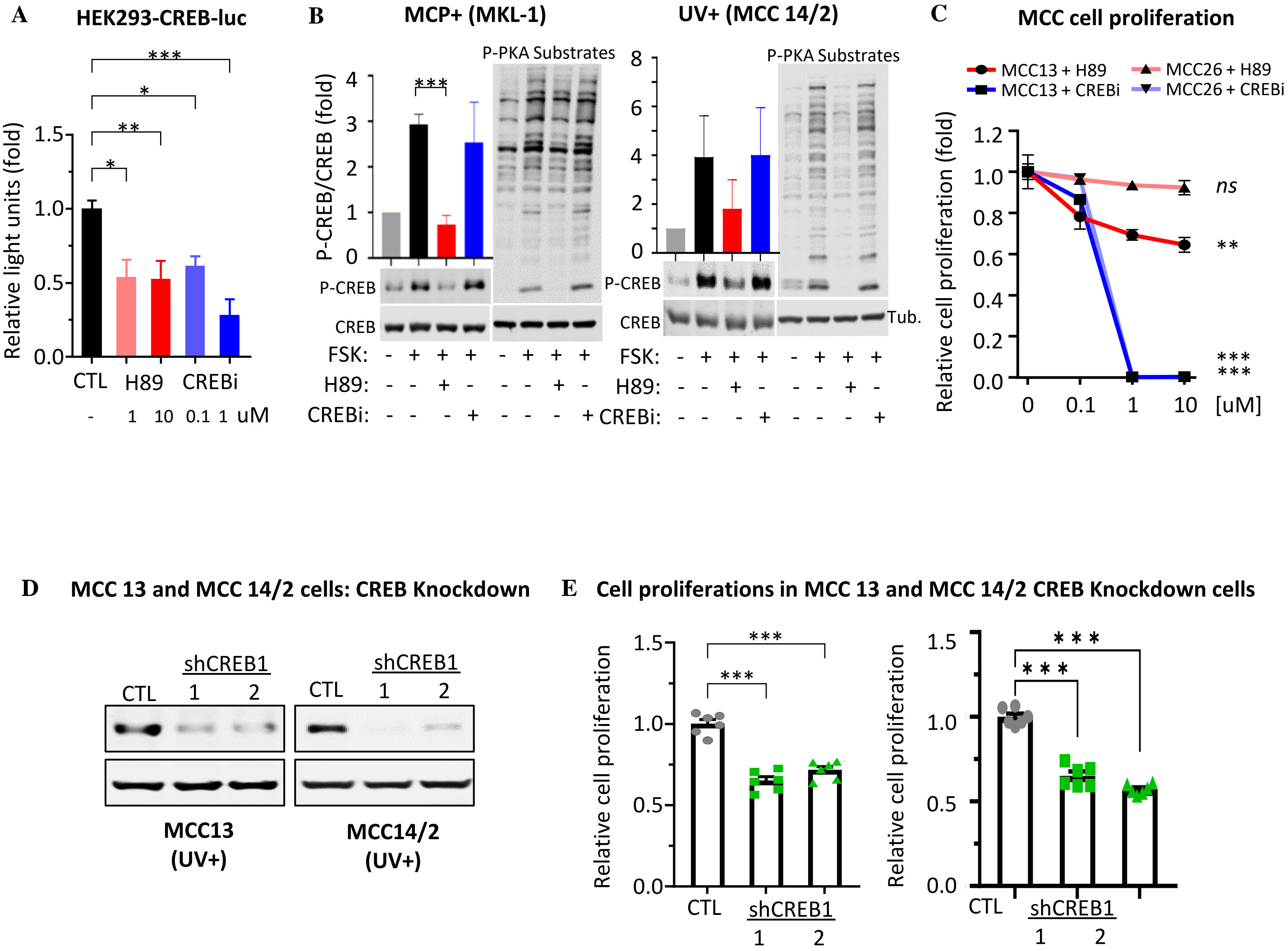

### Supplementary Figure S2 (Related to Figure 2)

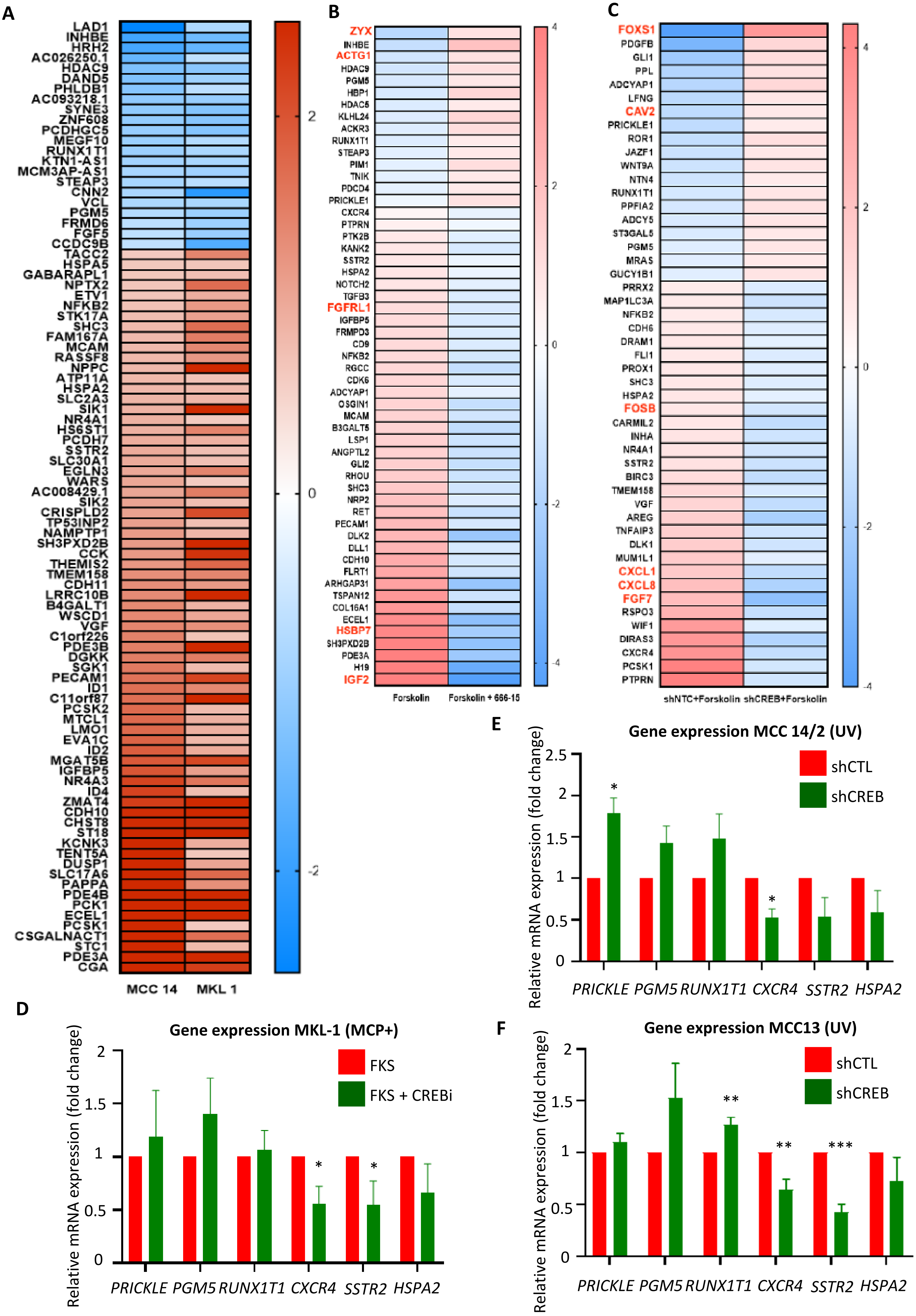

### Supplementary Figure S3 (Related to Figure 3)

**A** **Mutations**

| RTK family | | % Mutation (Patients) |
|---|---|---|
| **ErbB (EGFR)** | ErbB1 (EGFR) | 14,1% (9) |
| | ErbB2 (HER2/neu) | 9,4% (6) |
| | ErbB3 (HER3) | 14,1% (9) |
| | ErbB4 (HER4) | 28,1% (18) |
| **FGFR** | FGFR1 | 10,9% (7) |
| | FGFR2 | 7,8% (5) |
| | FGFR3 | 3,1% (2) |
| | FGFR4 | 9,4% (6) |

**B** **HEK293-CREB-luc**

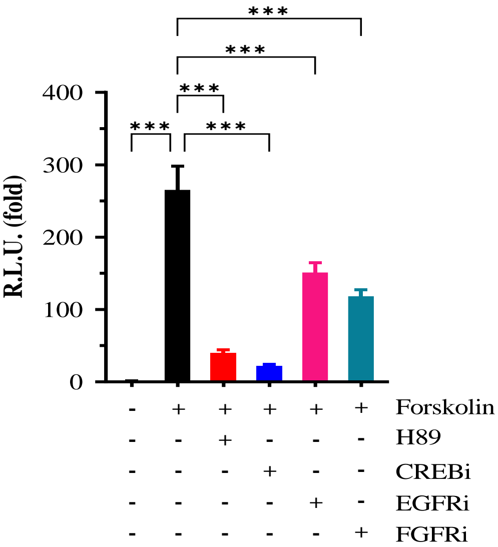


**C**

**MCC14/2 + EGF**

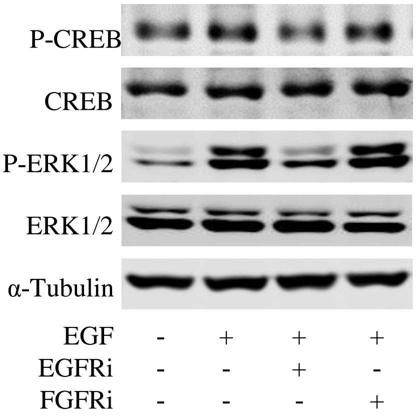


**MCC14/2 + FGF**

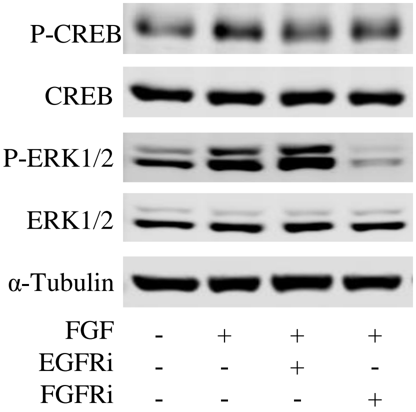


**D**

**Neuroendocrine & Merkel expressing KRTs**

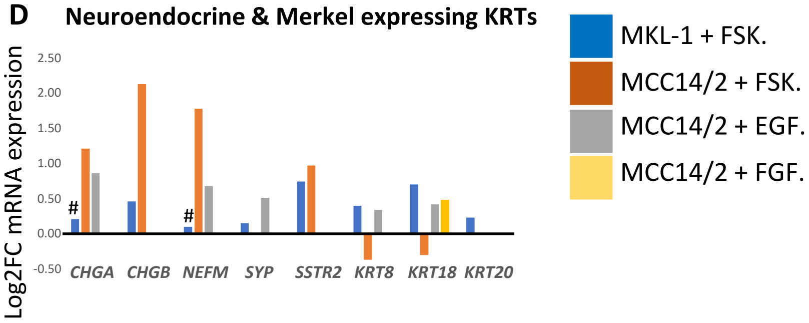


**Master transcription factors**

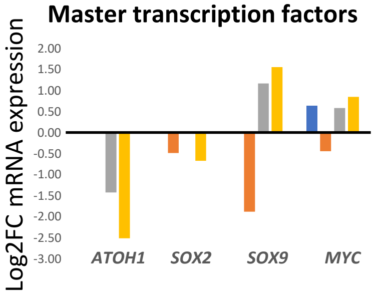


**EGFR & FGFR families**

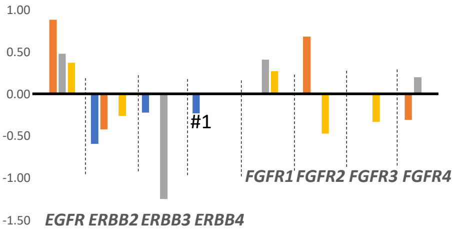


**E**

**Upregulated genes**
**MCC 14/2 shCREB1 vs. shCTL**

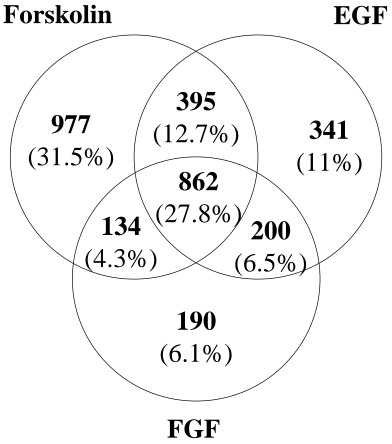


**Downregulated genes**
**MCC 14/2 shCREB1 vs. shCTL**

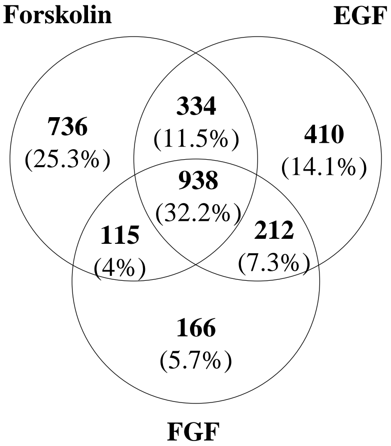


**F** **Gene expression MCC13 shCREB1 vs. shCTL**

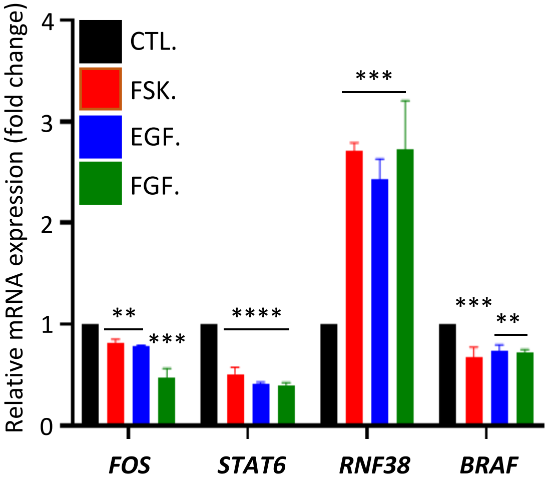

### Supplementary Figure S4: Related to Figure 4

**A**

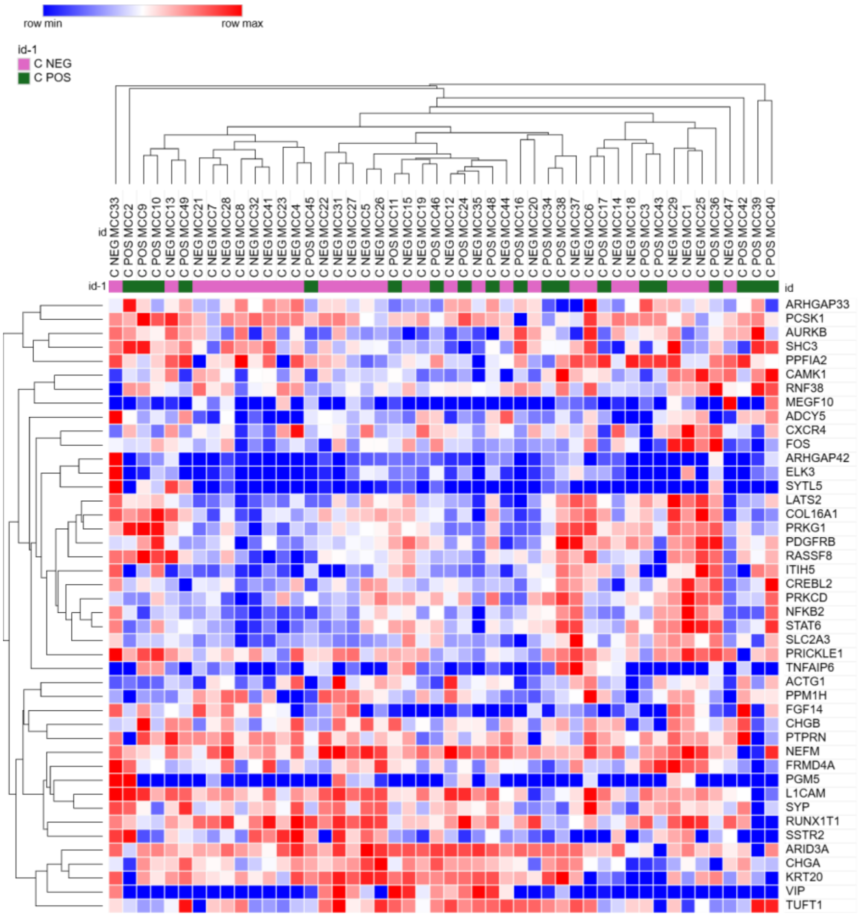


**B**

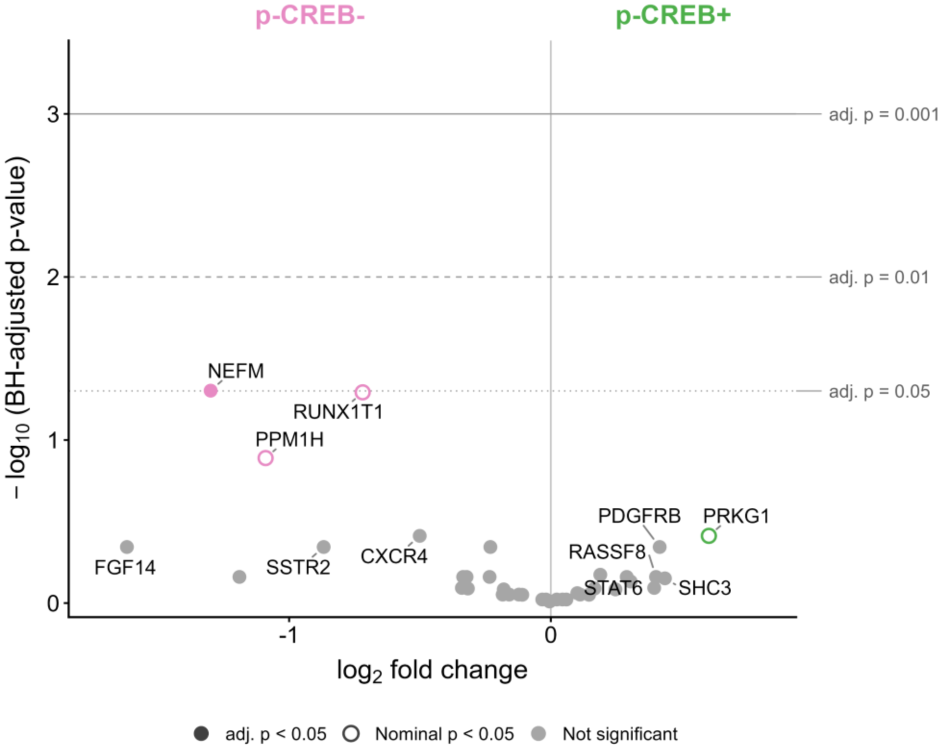


| | Log2_FC | P-value | BH.p.value | Function | mRNA-seq (CREB) |
| --- | --- | --- | --- | --- | --- |
| NEFM | -1.30 | 0.00135 | 0.0498 | Neuroendocrine | Down |
| RUNX1T1 | -0.72 | 0.00276 | 0.051 | (ETO)correpresor | Down |
| PPM1H | -1.10 | 0.0104 | 0.129 | Ppase (p27) | Down |
| PRKG1 | 0.60 | 0.0467 | 0.387 | Rho inhibitor. | Down (MCP-) |
| CXCR4 | -0.50 | 0.0523 | 0.387 | GPCR-Migration | Up |

### Supplementary Table S1. MCC cell lines overview

| Name | MCPyV Status | Origin/Cat. Number | Purchase/date | Lot. Number | References |
| --- | --- | --- | --- | --- | --- |
| **MCC 13** | Neg | ECACC/10092302 | MERCK (Sigma); 01/19/2016 | 13380713E | Leonard et al., 1995 |
| **MCC 14/2** | Neg | ECACC/10092303 | MERCK (Sigma); 01/19/2016 | n/a | Van Gele et al., 2002 |
| **MCC 26** | Neg | ECACC/10092304 | MERCK (Sigma); 01/19/2016 | 13410210S | n/d |
| **MKL-1** | Pos | ECACC/09111801 | MERCK (Sigma); 01/19/2016 | 14G031, P142 | Rosen et al., 1987 |

*Pos, positive; Neg, negative*

**Supplementary Table S2. Primer sequence of genes used in this study.**

| Gene target | Gene ID | Primer sequences | | Amplicon size (bp) |
| --- | --- | --- | --- | --- |
| *ACTB* | 60 | F | AGTGTGACGTGGACATCCGCAAAG | 163 |
| | | R | ATCCACATCTGCTGGAAGGTGGAC | |
| *CXCR4* | 7852 | F | ACTACACCGAGGAAATGGGCT | 133 |
| | | R | CCCACAATGCCAGTTAAGAAGA | |
| *FOS* | 2353 | F | GCAGAGCATTGGCAGGAG | 74 |
| | | R | CCCTTCGGATTCTCCTTTTCT | |
| *RASSF8* | 11228 | F | AGTTCAGAGGATTGTTTGTGGAG | 193 |
| | | R | CACATCACTAGCATACTGCCC | |
| *RNF38* | 152006 | F | GAAGAAGGGATCGTCTGTCTCG | 77 |
| | | R | CTGCTGTGCGTAAGGGAGAT | |
| *STAT6* | 6778 | F | CGAGTAGGGGAGATCCACCTT | 92 |
| | | R | GCAGGAGTTTCTATCAAGCTGTG | |
| *PRICKLE* | 144165 | F | GCAGAACTGCTCAAACCACG | 120 |
| | | R | CGTTTCACACTCAAGGCAGC | |
| *PGM5* | 5239 | F | GGGTTTGGGAGGAGTATGCC | 127 |
| | | R | TGCAACGTCCTGAGTCCATC | |
| *RUNX1T1* | 862 | F | GCCATCCTGACAAGGCTTTTAC | 70 |
| | | R | CAGACCGCGGCTTTGTATTC | |
| *SSTR2* | 6752 | F | TTCATGCTGGGTCTGCCTTT | 128 |
| | | R | GTCAGGCAGAAGATGCTGGT | |
| *HSPA2* | 3306 | F | TCAAGCAGACGGTGGAAGAC | 119 |
| | | R | CTCTGCCATCTGGTTTCGGT | |

Gene ID: NCBI identification number; Ref Seq: NCBI Reference Sequence; F: forward primer sequence; R: reverse primer sequence; bp: base pair.

Supplementary Table S11_Nanostring Gene Selection

CODESET DETAILS

| | Customer ID | Accession | Position | Target Sequence | Specific | Gene | Regulated by CREB (this study) |
|---|---|---|---|---|---|---|---|
| 1 | ABCF1 | NM_001090.2 | 851-950 | GATGTCCTCCCGCCAAGCCATGTTAGAAAATGCATCTGACATCAAGCTGGAGAAGTTCAGCATCTCCGCTCATGGCAAGGAGCTGTTCGTCAATGCAGAC | HouseKeeping | ABCF1 | N/A |
| 2 | ACTG1 | NM_001614.2 | 1616-1715 | AACCAGTTGTTTTGTCTTGCGGGTCTGTCAGGGTTGGAAAGTCCAAGCCGTAGGACCCAGTTTCCTTTCTTAGCTGATGTCTTTGGCCAGAACACCGTGG | Data related to Fig2. | ACTG1 | Repressed in MCC cells |
| 3 | ADCY5 | NM_183357.2 | 2351-2450 | CCCACTCCATATTCATGCTCAGCTTCTACCTGACCTGTTCCCTGCTGCTGACCTTGGTGGTGTTTGTGTCTGTGATCTACTCCTGCGTAAAGCTCTTCCC | Data related to Fig.3D. | ADCY5 | Repressed in MCC cells |
| 4 | ARHGAP33 | NM_052948.2 | 216-315 | CGCGGCTGGCTGACTGCGCCCATTTCCACTACGAGAACGTTGACTTTGGCCACATTCAGCTCCTGCTGTCTCCAGACCGTGAAGGGCCCAGCCTCTCTGG | Data related to Fig.2. | ARHGAP33 | Repressed in MCC cells |
| 5 | ARHGAP42 | NM_152432.2 | 4416-4515 | TCTTACTGTTGACCTCTGTGCACTGTAATAAGGTGTGTTGCTGGATCTTCTTGGTCGAGGTCCTTGGTGACCTTAGTAGTAATAACAGCATTGCTGACAC | Data related to Fig.3D. | ARHGAP42 | Repressed in MCC cells |
| 6 | ARID3A | NM_005224.2 | 2272-2371 | AGAATTTAATAAAACAGGGGAAAACCAAGGAACACTTGAATTTCTCAGGTTTTGGACATTCAGAGAGATGAATTGTGAGAACAGCAAAGAAATCCATCAG | Data related to Fig.3D. | ARID3A | Repressed in MCC cells |
| 7 | AURKB | NM_004217.2 | 616-715 | AGATGCTCTAATGTACTGCCATGGGAAGAAGGTGATTCACAGAGACATAAAGCCAGAAAATCTGCTCTTAGGGCTCAAGGGAGAGCTGAAGATTGCTGAC | Data related to Fig.3D. | AURKB | Activated in MCC cells |
| 8 | CAMK1 | NM_003656.3 | 551-650 | GTGCTGGATGCTGTGAAATACCTGCATGACCTGGGCATTGTACACCGGGATCTCAAGCCAGAGAATCTGCTGTACTACAGCCTGGATGAAGACTCCAAAA | Data related to Fig.3D. | CAMK1 | Activated in MCC cells |
| 9 | CHGA | NM_001275.3 | 293-392 | CTGCGCCGGGCAAGTCACTGCGCTCCCTGTGAACAGCCCTATGAATAAAGGGGATACCGAGGTGATGAAATGCATCGTTGAGGTCATCTCCGACACACTT | Neuroendocrine | CHGA | Activated in MCC cells |
| 10 | CHGB | NM_001819.1 | 1596-1695 | ACAGGGAGGAAGCTAGGTTTCAAGATAAACAATATAGCTCCCATCACACAGCTGAAAAGAGGAAGAGATTAGGGGAACTGTTCAACCCATACTACGACCC | Neuroendocrine & Fig 3D | CHGB | Activated in MCC cells |
| 11 | COL16A1 | NM_001856.3 | 2028-2127 | CCCTGCTTGTCCTGCAGCTCGGTTGTAGGGGCCCAGCATCTTGTGTCCTCCACAGGGGCCAGTGGAGATGTGGGTTCCCCTGGCTTTGGTCTGCCTGGCC | Data related to Fig.3D. | COL16A1 | Repressed in MCC cells |
| 12 | CREBL2 | NM_001310.2 | 381-480 | GAGTGCAAGAGAATGCCGAGCCCGAAAAAAGCTGAGATATCAGTATTTGGAAGAGTTGGTATCCAGTCGAGAAAGAGCTATATGTGCCCTCAGAGAGGAA | Data related to Fig.3D. | CREBL2 | Repressed in MCC cells |
| 13 | CXCR4 | NM_003467.2 | 1336-1435 | ATTGATGTGTGTCTAGGCAGGACCTGTGGCCAAGTTCTTAGTTGCTGTATGTCTCGTGGTAGGACTGTAGAAAAGGGAACTGAACATTCCAGAGCGTGTA | Data related to Fig2. | CXCR4 | Activated in MCC cells |
| 14 | ELK3 | NM_001303511.1 | 89-188 | CAAACACCAAATGGATTGCTTCTGACTCCGAGTCCACTGCTCTCCAGCATACATTTCTGGAGCAGCCTTAGTCCAGTTGCTCCGCTGAGTCCTGCCAGGC | Data related to Fig.3D. | ELK3 | Activated in MCC cells |
| 15 | FGF14 | NM_004115.3 | 303-402 | TACACTCTTCAACCTCATACCAGTGGGACTACGTGTTGTTGCCATCCAGGGAGTGAAAACAGGGTTGTATATAGCCATGAATGGAGAAGGTTACCTCTAC | Data related to Fig.3E. | FGF14 | Activated in MCC cells |
| 16 | FOS | NM_005252.2 | 1476-1575 | ACTCAAGTCCTTACCTCTTCCGGAGATGTAGCAAAACGCATGGAGTGTGTATTGTTCCCAGTGACACTTCAGAGAGCTGGTAGTTAGTAGCATGTTGAGC | Data related to Fig.3D. | FOS | Activated in MCC cells |
| 17 | FRMD4A | NM_018027.3 | 2567-2666 | AACGGCTCAGACCCCATGGACGACTGCTCGTCGTGCACCAGCCACTCGAGCTCGGAGCACTACTACCCGGCGCAGATGAACGCCAACTACTCCACGCTGG | Data related to Fig2. | FRMD4A | Repressed in MCC cells |
| 18 | G6PD | NM_000402.2 | 1156-1255 | ACAACATCGCCTGCGTTATCCTCACCTTCAAGGAGCCCTTTGGCACTGAGGGTCGCGGGGGCTATTTCGATGAATTTGGGATCATCCGGGACGTGATGCA | HouseKeeping | G6PD | N/A |
| 19 | ITIH5 | NM_030569.4 | 921-1020 | TGCACTACTTTGCTCCTAAAGACCTTCCTCCTTTACCCAAGAATGTGGTATTCGTGCTTGACAGCAGTGCTTCTATGGTGGGAACCAAACTCCGGCAGAC | Data related to Fig.2. | ITIH5 | Repressed in MCC cells |
| 20 | KRT20 | NM_019010.1 | 1246-1345 | ACAGTCGTGCAAGAAGTAGTGGATGGCAAGGTCGTGTCATCTGAAGTCAAAGAGGTGGAAGAAAATATCTAAATAGCTACCAGAAGGAGATGCTGCTGAG | Neuroendocrine | KRT20 | N/A |
| 21 | L1CAM | NM_024003.2 | 3241-3340 | TTCAGGTTCCATATCTTGTTCAAAGCCTTGGGAGAAGAGAAGGGTGGGGCTTCCCTTTCGCCACAGTATGTCAGCTACAACCAGAGCTCCTACACGCAGT | Data related to Fig.2. | L1CAM | Repressed in MCC cells |
| 22 | LATS2 | NM_014572.2 | 4283-4382 | TGCATATCTAGTATAATAGGAAGTGTGAGCAAGGTGATGATGTGGCTGTGATTTCCGACGTCTGGTGTGTGGAGAGTACTGCATGAGCAGAGTTCTTCTA | Data related to Fig.3D. | LATS2 | Repressed in MCC cells |
| 23 | MEGF10 | NM_001256545.1 | 497-596 | CATTCTAAACTGGTTTAAATGCACGCGGCACAGAGTCAGCTATCGGACAGCCTATCGACATGGGGAGAAGACTATGTATAGGCGCAAGTCTCAGTGTTGT | Data related to Fig.3E. | MEGF10 | Activated in MCC cells |
| 24 | NEFM | NM_005382.2 | 2976-3075 | TGTATGTACCTGGGAAATTTGCCGATTTCCTAAGCTGTTGGAAGGGGGTCACTTAAGGGGGGATGTCTTGAGATGTATTATGCAAAGTACCAACTGAGCC | Neuroendocrine | NEFM | Repressed in MCC cells |
| 25 | NFKB2 | NM_002502.2 | 826-925 | ATCTCCGGGGGCATCAAACCTGAAGATTTCTCGAATGGACAAGACAGCAGGCTCTGTGCGGGGTGGAGATGAAGTTTATCTGCTTTGTGACAAGGTGCAG | Data related to Fig.2 &3D. | NFKB2 | Activated in MCC cells |
| 26 | PCSK1 | NM_000439.3 | 2274-2373 | AGTGCAAAGCTCAACATCCCTTATGAAAACTTCTACGAAGCCCTGGAAAAGCTGAACAAACCTTCCCAGCTTAAAGACTCTGAAGACAGTCTGTATAATG | Data related to Fig.2. | PCSK1 | Activated in MCC cells |
| 27 | PDGFRB | NM_002609.3 | 266-365 | CCCCTTCCTCCATCCCTCTGTTCTCCTGAGCCTTCAGGAGCCTGCACCAGTCCTGCCTGTCCTTCTACTCAGCTGTTACCCACTCTGGGACCAGCAGTCT | Data related to Fig.3D. | PDGFRB | Repressed in MCC cells |
| 28 | PGM5 | XM_024447573.1 | 264-363 | GGCAGCTCGGGCGGTCTGGCAGCGGAGAAGGTGGGTGGGAGAAAACTTTACAGGAAGGCAGAAGCAATCTCTGCCGAGAGAGTCAGCCGAGCGGCCGCGC | Data related to Fig.2. | PGM5 | Repressed in MCC cells |
| 29 | PPFIA2 | NM_001220473.2 | 2067-2166 | CAAAGGTGAAATCTCTTGGGGATCACGAGTGGAATAGAACTCAACAGATTGGAGTACTAAGCAGCCACCCTTTTGAAAGTGACACTGAAATGTCTGATAT | Data related to Fig.2. | PPFIA2 | Repressed in MCC cells |
| 30 | PPM1H | NM_020700.1 | 871-970 | TCATCGGAGCGCTTGAAAGTGCATTCAAGGAAATGGACCTACAGATAGAACGAGAGAGGAGTTCATATAATATATCTGGTGGCTGCACGGCCCTCATTGT | Data related to Fig.2. | PPM1H | Repressed in MCC cells |
| 31 | PRICKLE1 | NM_153026.1 | 1336-1435 | AGTTTCCTGGCCTCTCAGGCAATGCTGATGACACCCTTTCTCGAAAATTGGATGATCTGAGTCTCTCCAGACAAGGAACAAGTTTTGCCAGTGAAGAATT | Data related to Fig.2. | PRICKLE1 | Repressed in MCC cells |
| 32 | PRKCD | NM_006254.3 | 2166-2265 | ACCATAAACTGGACTCTGCTGGAAAAGCGGAGGTTGGAGCCACCTTTCAGGCCCAAAGTGAAGTCACCCAGAGACTACAGTAACTTTGACCAGGAGTTCC | Data related to Fig.3D. | PRKCD | Repressed in MCC cells |
| 33 | PRKG1 | NM_006258.3 | 995-1094 | CAGTCTTTCTTAGAACTTTAGGAAAAGGAGACTGGTTTGGAGAGAAAGCCTTGCAGGGGGAAGATGTGAGAACAGCAAACGTAATTGCTGCAGAAGCTGT | Data related to Fig.3D. | PRKG1 | Repressed in MCC cells |
| 34 | PTPRN | NM_001199763.1 | 477-576 | TTCTCCAACGCTTACAAGGTGTGCTCCGACAACTCATGTCCCAAGGATTGTCCTGGCACGATGACCTCACCCAGTATGTGATCTCTCAGGAGATGGAGCG | Data related to Fig.2. | PTPRN | Activated in MCC cells |
| 35 | RASSF8 | NM_007211.2 | 1236-1335 | AAGGCCAGCAGAGTCTGAGGTTGGAAAATGGCATCAAAGCTGTGGAAAGATCTCTTGGACAAGCCACCAAACGCTTACAGGACAAAGAACAGGAACTGGA | Data related to Fig.3D. | RASSF8 | Repressed in MCC cells |
| 36 | RNF38 | NM_194328.2 | 1504-1603 | CCCTTATCATCCCAGCTTACTGCCATATGTGTTATCAATGCTTCCAGTGCCACCTGCAGTGGGCCCAACTTTCAGCTTTGAATTAGATGTAGAAGATGGA | Data related to Fig.3D. | RNF38 | Repressed in MCC cells |
| 37 | RUNX1T1 | NM_004349.2 | 1086-1185 | CTTTGACAGAGAGCCTTTGCACTCAGAACATCCAAGCAAGCGACCATGCACTATTAGCCCAGGCCAGCGGTACAGTCCAAATAACGGCTTATCCTACCAG | Data related to Fig.2. | RUNX1T1 | Repressed in MCC cells |
| 38 | SDHA | NM_004168.1 | 231-330 | TGGAGGGGCAGGCTTGCGAGCTGCATTTGGCCTTTCTGAGGCAGGGTTTAATACAGCATGTGTTACCAAGCTGTTTCCTACCAGGTCACACACTGTTGCA | HouseKeeping | SDHA | N/A |
| 39 | SHC3 | NM_016848.5 | 926-1025 | AAAATGCTGTCCAGCATCTTGGGAAAGAGCAACCTCCAGTTTGCGGGAATGAGCATCTCTCTGACCATCTCCACGGCCAGTCTGAACCTGCGAACTCCGG | Data related to Fig.2. | SHC3 | Activated in MCC cells |
| 40 | SLC2A3 | NM_006931.2 | 111-210 | GAGATGCTGTAATGGTAAGACTTTGGATCCTTCCTGAGGACGTGGAGAAAACTTGCTGCTGAGAAGGACATTTTGAAGGTTTTGTTGGCTGAAAAAGCTG | Data related to Fig.2. | SLC2A3 | Activated in MCC cells |
| 41 | SSTR2 | NM_001050.2 | 1061-1160 | AGGTGAAGTCCTCTGGAATCCGAGTGGGCTCCTCTAAGAGGAAGAAGTCTGAGAAGAAGGTCACCCGAATGGTGTCCATCGTGGTGGCTGTCTTCATCTT | Neuroendocrine & Fig.2. | SSTR2 | Activated in MCC cells |
| 42 | STAT6 | NM_003153.3 | 2031-2130 | AGAACATCCAGCCATTCTCTGCCAAAGACCTGTCCATTCGCTCACTGGGGGACCGAATCCGGGATCTTGCTCAGCTCAAAAATCTCTATCCCAAGAAGCC | Data related to Fig.3D. | STAT6 | Activated in MCC cells |
| 43 | SYP | NM_003179.2 | 2266-2365 | TAGTGCCTGTGATCGTGTGTTGCCATTTTGTCTGGCTGTGGCCCCTCCTTCTCCCCTCCAGACCCCTACCCTTTCCCAAACCCTTCGGTATTGTTCAAAG | Neuroendocrine | SYP | N/A |
| 44 | SYTL5 | NM_138780.2 | 2681-2780 | TGTCTTTTCCTACCATTAGCAAACTGAGACCTGGGATTCTGCTTCCCTGCCATTTCTCACCTGACAGTGTTGGGACATGAGGGGAGAGATGTCAGTAGTA | Data related to Fig.3E. | SYTL5 | Activated in MCC cells |
| 45 | TBP | NM_001172085.1 | 588-687 | ACAGTGAATCTTGGTTGTAAACTTGACCTAAAGACCATTGCACTTCGTGCCCGAAACGCCGAATATAATCCCAAGCGGTTTGCTGCGGTAATCATGAGGA | HouseKeeping | TBP | N/A |
| 46 | TNFAIP6 | NM_007115.2 | 251-350 | GAATTTGAAGGCGGCCATCTCGCAACTTACAAGCAGCTAGAGGCAGCCAGAAAAATTGGATTTCATGTCTGTGCTGCTGGATGGATGGCTAAGGGCAGAG | Data related to Fig.3E. | TNFAIP6 | Repressed in MCC cells |
| 47 | TUBB | NM_178014.2 | 1956-2055 | TTCTAAGTATGTCCATTTCCCATCTCAGCTTCAAGGGAGGTGTCAGCAGTATTATCTCCACTTTCAATCTCCCTCCAAGCTCTACTCTGGAGGAGTCTGT | HouseKeeping | TUBB | N/A |
| 48 | TUFT1 | NM_001126337.1 | 1776-1875 | TGTACATTCAGGGAGTAGCCTTTTGCGGAAAAATTCTCTAGGGCTACAGACAGTCATGTGTGACTTCTCTCTGCTGTGAAAACTCCCAGAGTCTCTTTAG | Data related to Fig.2. | TUFT1 | Repressed in MCC cells |
| 49 | VIP | NM_003381.2 | 381-480 | CACCCTATTATGATGTATCCAGAAATGCCAGGCATGCTGATGGAGTTTTCACCAGTGACTTCAGTAAACTCTTGGGTCAACTTTCTGCCAAAAAGTACCT | Neuroendocrine | VIP | N/A |
